# Dehydroepiandrosterone, one of the most abundant steroids in the human body, is metabolized by the gut bacterial enzyme AsiR

**DOI:** 10.64898/2026.12.01.770601

**Authors:** Gabriela Arp, Angela K. Jiang, Apostolos G. Gittis, Maggie R. Grant, Daniel Bloor, David N. Garboczi, Keith Dufault-Thompson, Yue Li, Brantley Hall, Xiaofang Jiang

**Affiliations:** Department of Cell Biology and Molecular Genetics, University of Maryland, College Park, College Park, Maryland, USA; National Library of Medicine, National Institutes of Health, Bethesda, Maryland, USA; Structural Biology Section, Research Technologies Branch, National Institute of Allergy and Infectious Diseases, National Institutes of Health, Bethesda, Maryland, USA; Department of Chemistry & Biochemistry, University of Maryland, College Park, MD, USA; Center for Bioinformatics and Computational Biology, University of Maryland, College Park, College Park, Maryland, USA

## Abstract

Steroid hormones such as dehydroepiandrosterone (DHEA) exist at the interface of host and microbial metabolism, yet the mechanisms by which gut microbes transform DHEA remain poorly understood. In this study, we identify AsiR, a previously uncharacterized steroid Δ^5–4^ isomerase/3-keto reductase, as the enzyme catalyzing DHEA to androstenedione conversion. Using LC–MS and a stepwise enzymatic reconstruction, we define the microbial pathway in which AsiR catalysis is followed by 5β/5α-reductase conversion of androstenedione to androstanedione and 3β-hydroxysteroid dehydrogenase conversion of androstanedione to (3β,5α;3β,5β)-3-hydroxyandrostan-17-one. We find evidence for potential cross-feeding of DHEA metabolites between *Bacteroides thetaiotaomicron* and *Paludibacteraceae bacterium*. We pinpoint key catalytic residues of AsiR and other pathway-relevant enzymes and confirm their substrate specificity, with AsiR showing the highest affinity for DHEA. Metagenomic analysis reveals that *asiR* is widespread in human gut microbiomes and significantly enriched in women with polyendocrine metabolic ovarian syndrome (PMOS). Together, these findings establish a previously unrecognized microbial pathway for DHEA metabolism and implicate AsiR as a key link between gut microbial activity and host steroid homeostasis.

## Introduction

Steroids are lipophilic and derived from cholesterol, making them insoluble in bodily fluids^1^. The adrenal cortex and gonads use zone-specific enzymes to synthesize steroids, with specialized roles in maintaining physiological homeostasis^2^. Adrenal androgens, composed primarily of dehydroepiandrosterone (DHEA), are important in human physiology and are elevated in women with polyendocrine metabolic ovarian syndrome (PMOS), formerly polycystic ovarian syndrome (PCOS)^3,4^.

DHEA, among the most abundant steroids in the body, is a C-19 prosteroid and a central precursor to androstenedione, androstanedione, androsterone and other active androgens and estrogens, accounting for approximately half of the androgens in men and the majority of active estrogens in perimenopausal women^5,6,7^. Imbalances in DHEA levels have been linked to androgenic disorders. In a mouse model, DHEA administered subcutaneously with a high-fat diet led to metabolic parameters echoing clinical PMOS^8^. DHEA is conjugated by the host to dehydroepiandrosterone sulfate (DHEA-S), an inactive form that can be stored, but it is readily converted back to its active form by host enzymes^9,10^.

Steroids are classically studied in host tissues, where prosteroids like DHEA require peripheral activation and conversion performed by hydroxysteroid dehydrogenases, sulfotransferases, and reductases in eukaryotic tissues^2,3,11–14^. However, only a fraction remain confined to systemic circulation after hepatic conjugation^15^. In healthy subjects, DHEA and its sulfated form represent about 0.8-10.8% for women (0.056-0.68 mg/day) and 0.87-11.5% (0.113-1.49 mg/day) for men of total excreted hormone in bile, where they are exposed to gut microbes^16^.

Increasing evidence shows that gut commensal microbes transform steroid hormones and other host-derived molecules in the anoxic gut^17–23^. For example, colonic glucuronidated androstenedione, a metabolite derived from DHEA, decreased whereas free androstenedione increased, suggesting microbial-initiated deconjugation and metabolism^24^. Human fecal studies also identify 5β-androgen metabolites such as androsterone in stool, confirming gut microbial reduction of androgen precursors like DHEA^25^. As such, the gut is a convergence point for additive or competitive roles of host and microbial metabolism, generating metabolites that are not confined to the intestinal lumen and can be reabsorbed back into circulation to affect the host^26–28^.

Bacteroidetes, one of the dominant gut phyla, contain steroid-transforming enzymes^22,29^. Sato et al. identified an operon encoding a 5α-reductase, 5β-reductase, and a short chain 3β-hydroxysteroid dehydrogenase/isomerase (3β-HSDH/I), present in culturable *Bacteroides* strains and unculturable Paludibacteraceae, that produce lithocholic acid isoforms^29^. These studies establish that gut microbial steroid metabolism is mediated by modular enzymatic pathways encoded in discrete operons. The reactions involve the reduction or oxidation of carbon double bonds within the steroid core and ketone to hydroxyl interconversions, using the most common electron donors and acceptors^15,27,30–32^. Additionally, gut 17α/β-hydroxysteroid dehydrogenases can reduce the 17-keto group of androstenedione, providing an additional route for downstream steroid metabolism^18^.

Recent work from our group has expanded the range of known gut microbial steroid-transforming enzymes. We previously characterized a fused 3β-hydroxysteroid dehydrogenase/isomerase–5β-reductase that metabolizes pregnenolone to epipregnanolone^17^, as well as a steroid Δ5–4 isomerase/3-keto reductase metabolizing cholesterol to cholestenone^23^. Informed by steroid metabolites detected in human stool^24,25^ and a characterized genital skin pathway^7^, we proposed a microbial DHEA conversion pathway beginning with a steroid Δ^5–4^ isomerase/3-keto reductase that converts DHEA to androstenedione, a 5β/5α-reductase then reduces androstenedione to androstanedione, followed by 3β-HSDH reduction to (3β,5α;3β,5β)-3-hydroxyandrostan-17-one.

However, the specific microbial genes responsible for transforming adrenal androgens such as DHEA remain largely unknown. In this study, we identify AsiR, <u>a</u>ndro<u>s</u>teroid isomerase <u>r</u>eductase, a previously uncharacterized steroid Δ^5–4^ isomerase/3-keto reductase in *Paludibacteraceae bacterium.* We determine its substrate specificity and secondary and predicted tertiary structure, as well as that of the Sato et al. 5β-reductase. Metagenomic analyses across thousands of stool metagenomes reveal that *asiR* is abundant and prevalent in males and females, but significantly enriched in women with the hyperandrogenic disorder PMOS, linking microbial androgen metabolism to host endocrine-associated disease. These findings establish gut microbial DHEA metabolism and implicate the gut microbiome as a contributor to androgen synthesis.

## Results

### LC-MS analysis identifies Δ^5–4^ isomerase/3-keto reductase essential for prosteroid metabolism

To identify the enzyme catalyzing the initial step and the remaining pathway, we built upon existing literature and our previous identification of analogous steroid conversions^17,23^(**Fig. 1a)**. Guided by sequence homology to a previously identified Δ^5–4^ isomerase/3-keto reductase^17,23^, we identified a putative Δ^5–4^ isomerase/3-keto reductase in *P. bacterium* **(Fig. 1b)**. The structure shared a high TM-score with SpiR (0.978) and 35% sequence identity **(Fig. 1b)**. This gene is located adjacent to the aforementioned steroid-metabolism operon^29^. Several cultured *Bacteroides* species – *B. thetaiotaomicron* VPI-5482, *B. cellulosilyticus* CL02T12C19, *B. fragilis* CL07T00C01*, B. fragilis* 3_1_12, and *B. dorei* CL02T00C15– carry this operon consisting of 5α-reductase, 5β-reductase, and 3β-HSDH/I **(Fig.1c)**. *P. bacterium* contains a homologous operon that is accompanied by the adjacent Δ^5–4^ isomerase/3-keto reductase, suggesting that together the operon and putative gene could perform the entire DHEA-to-3-hydroxyandrostan-17-one conversion (**Fig. 1c**).

**Figure 1:**
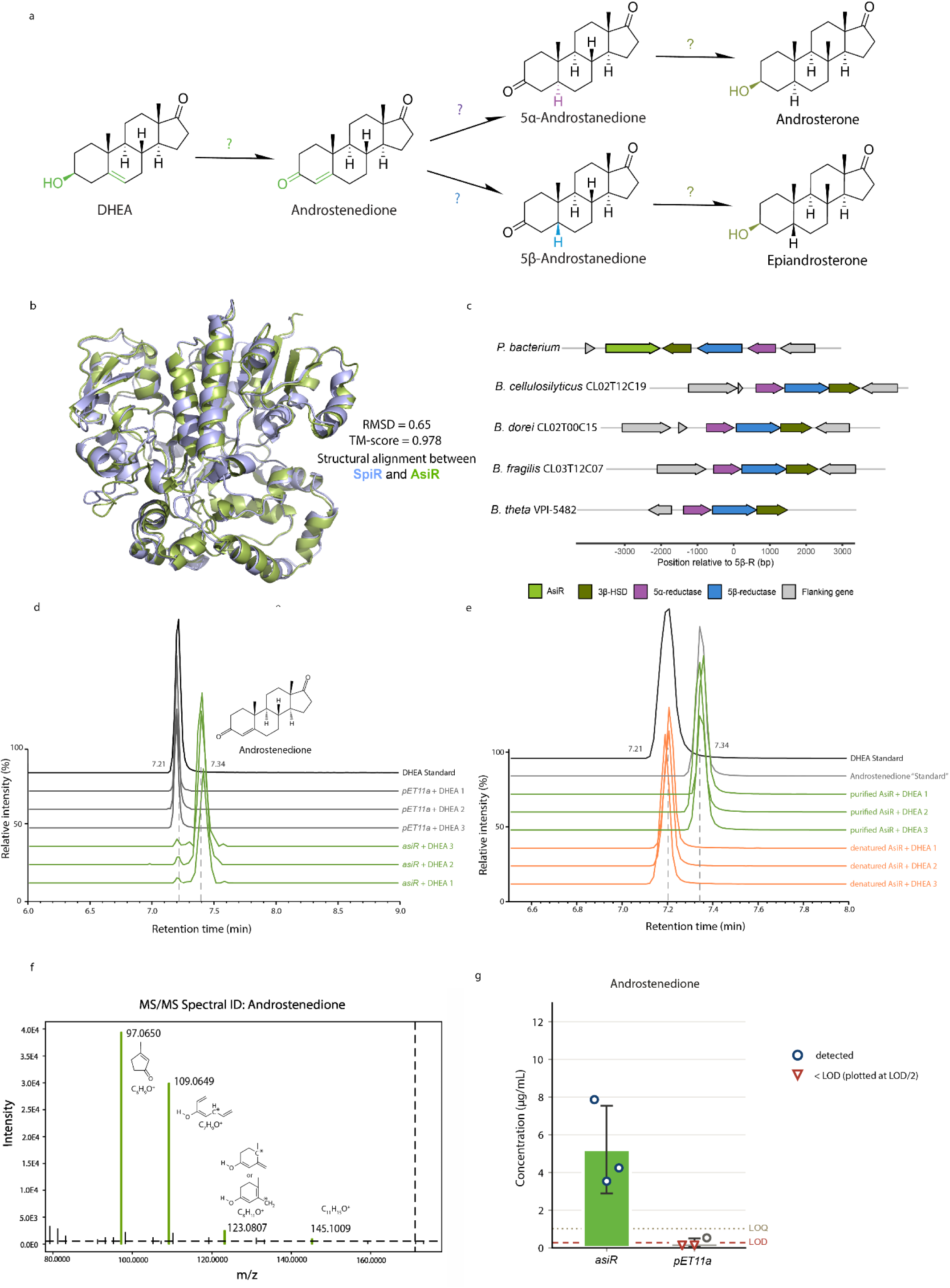
Characterization of enzymatic pathway and identification of bacterial steroid Δ^5–4^ isomerase/3-keto reductase. **(a)** Proposed DHEA metabolic pathway performed by gut commensal microbes **(b)** AlphaFold-predicted structural alignment of SpiR (blue) and AsiR (green). **(c)** Pathway-relevant genes shown as operon in culturable Bacteroidales strains and AsiR and operon shown in unculturable *P. bacterium*. **(d)** LC-MS chromatogram showing vector control contained DHEA indicated by comparison to DHEA standard, while *asiR* incubation with DHEA generated a peak corresponding to androstenedione m/z. **(e)** LC-MS chromatogram showing purified AsiR incubation with DHEA resulted in the generation of androstenedione (green) not observed in the denatured enzyme control (orange). The androstenedione standard (grey) is not a true standard but produced through whole cell assay incubation of AsiR with DHEA and validated using LC-MS/MS. **(f)** Androstenedione fragmentation pattern, assigned molecular chemical formulas, and corresponding structures, when available, resulting from MS/MS used to confirm androstenedione presence. **(g)** *asiR* or pET11a were incubated with DHEA and whole-cell extracts were quantified by targeted GC–MS against a calibration curve. Bars show mean ± SD of three biological replicates; circles are individual replicates and red triangles values below the limit of detection, plotted at LOD/2. Androstenedione was below the LOD in two of three vector-control replicates. Dashed and dotted lines mark the LOD and LOQ.

We refer to the candidate steroid Δ^5–4^ isomerase/3-keto reductase as AsiR, <u>a</u>ndro<u>s</u>teroid isomerase <u>r</u>eductase. Using annotated genomes reported in prior studies^22,29^ we identified and individually amplified 5α-reductase, 5β-reductase, 3β-HSDH, and together as an operon from *B. thetaiotaomicron* VPI-5482 **(Fig. 1c)**. We demonstrated co-transcription of these genes supporting an operon organization using RT-PCR **(Fig. S1)**. We also synthesized *00810* (5α-reductase)*, 00809* (5β-reductase)*, 00811* (3β-HSDH), and the homologous operon from *P*. *bacterium* metagenome-assembled genomes. *P. bacterium* was chosen because it contains both AsiR and the downstream operon; *B. thetaiotaomicron* carries the operon but lacks AsiR.

We heterologously expressed *P. bacterium* AsiR in *E. coli* incubated with DHEA and used LC-MS/MS to confirm AsiR’s ability to convert DHEA to androstenedione **(Fig. 1d);** reconstitution of this reaction with purified AsiR further confirmed that AsiR alone is sufficient to oxidize and isomerize DHEA to androstenedione (**Fig. 1e**). Compound identity was assigned as androstenedione based on MS/MS fragmentation patterns that were consistent with available reference spectra (HMDB0000053)^33^**(Fig. 1f)**. In addition to LC-MS/MS, GC-MS provided direct evidence of AsiR incubation with DHEA producing androstenedione (**Fig 1g**).

### Functionally validating additional genes driving DHEA metabolism

To characterize the remaining pathway, we heterologously expressed the remaining pathway-relevant enzymes of the operon from both *P. bacterium* and *B. thetaiotaomicron* in *E. coli*. We found *P. bacterium* encodes a pathway where AsiR catalyzes the initial conversion of DHEA to androstenedione, followed by a 5β-reductase/5α-reductase and a downstream 3β-hydroxysteroid dehydrogenase (3β-HSDH), which shares no sequence homology with AsiR, and collectively convert androstenedione to androstanedione to (3β,5α;3β,5β)-3-hydroxyandrostan-17-one **(Fig. 2a).** The co-expression of the operon with *asiR,* enabled complete conversion of DHEA **(Fig. 2a).** The operon with *asiR* generating epiandrosterone (3β,5α) was also seen in the GC-MS results**(Fig. 2b).**

**Figure 2:**
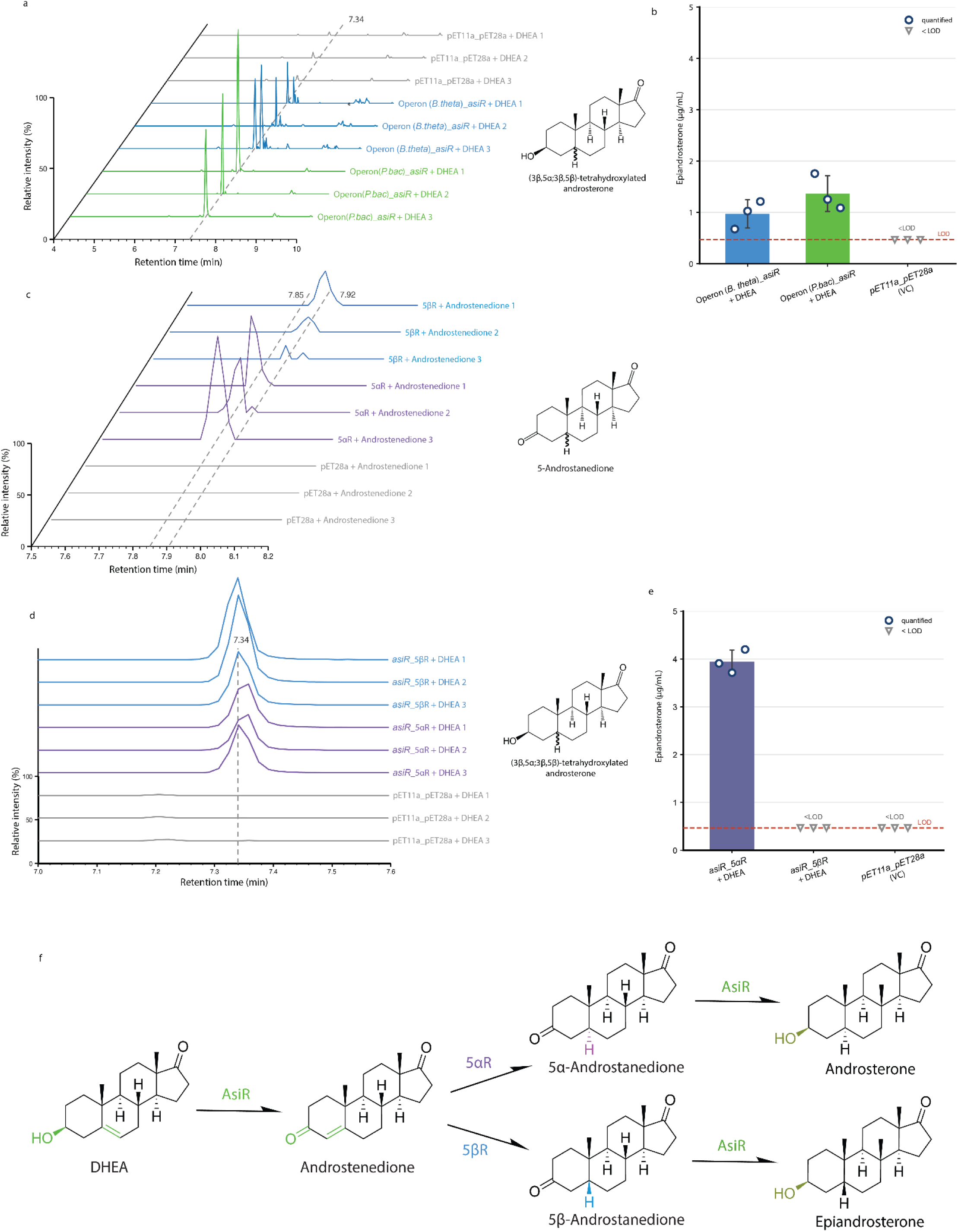
Functionally validating additional genes driving DHEA metabolism. **(a)** LC-MS chromatogram showing *asiR* and *P. bacterium*’s operon incubated with DHEA (green) and *asiR* and *B. thetaiotaomicron*’s operon with DHEA (blue) resulted in (3β,5α;3β,5β)-3-hydroxyandrostan-17-one compared to the vector control (grey). **(b)** Bar-graph of the GC-MS data showing epiandrosterone (3β,5α) generated in operon samples (blue, green) not seen in the vector control **(c)** LC-MS chromatogram showing 5β-reductase (blue) or 5α-reductase (purple) incubated with androstenedione generated androstanedione compared to the vector control (grey). **(d)** LC-MS chromatogram showing *asiR* and either 5β-reductase (blue) or 5α-reductase (purple) incubated with DHEA demonstrating (3β,5α;3β,5β)-3-hydroxyandrostan-17-one generation compared to the vector control (grey). The structure of the metabolite produced is displayed to the right of each respective chromatogram. **(e)** Bar-graph of the GC-MS data showing epiandrosterone (3β,5α) generated in the *asiR_5*αR samples (purple), not seen in the *asiR_5*βR or vector control **(f)** The entire pathway with enzymes is shown at the bottom.

To circumvent the commercially unavailable key steroid intermediates, we reconstructed the pathway using a stepwise enzymatic incubation strategy. DHEA was first incubated with the heterologously expressed AsiR, generating androstenedione, which was verified by LC–MS/MS and GC-MS and used to confirm enzyme function **(Fig. 1f,g).** The androstenedione was subsequently incubated with the heterologously expressed 5β-reductase and 5α-reductase from *B. thetaiotaomicron*, resulting in reduction to downstream metabolite, androstanedione. LC-MS analysis revealed two distinct peaks corresponding to the expected m/z of androstanedione at 7.92 and 7.85 minutes, respectively **(Fig. 2c)**. Although MS/MS fragmentation confirmed both products exhibited the fragmentation pattern characteristic of androstanedione, it could not independently distinguish between 5β-and-5α-isomers. (**Fig. 2c, S14a,b**). The chromatographic separation of the two products, with the 5α-isomer eluting before the 5β-isomer, was consistent with previously reported retention-time differences for these stereoisomers^34^. Neither product showed an MS/MS fragmentation pattern consistent with testosterone, the expected product of 17-keto reduction of androstenedione, providing no evidence for reduction at the 17-keto position.

We also found that incubation of DHEA with AsiR and either 5α-reductase or 5β-reductase, resulted in conversion all the way to (3β,5α;3β,5β)-3-hydroxyandrostan-17-one **(Fig. 2d)**. GC-MS results indicate AsiR co-incubated with 5α-reductase generated epiandrosterone (3β,5α), supporting the peak seen at 7.34 minutes (**Fig. 2e**) while AsiR co-incubated with 5β-reductase did not generate this isomer. However, there was a peak at 7.32 minutes at the desired m/z, leading us to believe this co-incubation generates epietiocholanolone (3β,5β), although we do not have a standard to prove this **(Fig. 2d).** This suggests that AsiR may contribute not only to the initial Δ5–4 isomerization step but possibly also to the downstream reduction to the final 3-hydroxyandrostan-17-one, although an endogenous *E. coli* reductase cannot be excluded **(Fig. 2f)**. That would imply overlapping activity with 3β-HSDH/I, potentially reducing the need for rigid and step-specific enzymes.

### Growth assays and co-occurrence suggest potential cross-feeding between *B. thetaiotaomicron* and *asiR*-encoding microbes

*B. thetaiotaomicron* does not encode AsiR and did not generate androstenedione when cultured with DHEA **(Fig. S2)**. However, when incubated with AsiR-produced androstenedione, it depleted androstenedione relative to control **(Fig. S3)**. Although *B. thetaiotaomicron* was able to deplete both DHEA and androstenedione over 24 hours, only androstenedione significantly promoted its growth **(Fig. S4a-c).** Instead, LC-MS analysis reveals *B. thetaiotaomicron* incubated with DHEA generated DHEA-S, consistent with previously characterized activity of its sulfotransferase BtSULT^35^ (**Fig. S4d**). This suggests that *B. thetaiotaomicron* sulfates DHEA rather than producing androstenedione, a reaction that requires the ATP-dependent synthesis of the activated sulfate donor PAPS and does not generate NADH, as is what occurs during AsiR-mediated DHEA oxidation^36^. Our data suggest that the sulfation route may create an energetic cost rather than provide a possible metabolic benefit.

Although, *P. bacterium* may carry out the full pathway independently, these findings support a potential cross-species model in which DHEA metabolism is initiated by another *asiR*-encoding species and the resulting androstenedione is used by *B. thetaiotaomicron*^37^. Consistent with this model, our analyses indicate that *asiR*-encoding species’ relative abundance significantly correlates with *Bacteroides* in healthy adult metagenomic samples (Spearman’s ρ = 0.60, *p* = 2.03 × 10^-82^) (**Fig. S5**). Given that DHEA and androstenedione readily diffuse across cell membranes, metabolic intermediates could be exchanged between species, enabling complementary contributions to the overall pathway.

### AsiR is primarily distributed in uncultured gut Bacteroidales species

We profiled the taxonomic distribution of AsiR and found putative AsiR in 637 species. Of the species identified, 630 out of 637 of these were in a diverse set of families within the order Bacteroidales, including Barnesiellaceae, Paludibacteraceae, and Muribaculaceae (Fig. 3a). The Bacteroidales families encoding AsiR were not limited to a single clade (Fig. 3b). This suggests that *asiR* is not a core function of Bacteroidales but rather a specialized function possibly acquired independently by multiple select lineages, or that this gene family was lost in other clades.

**Figure 3:**
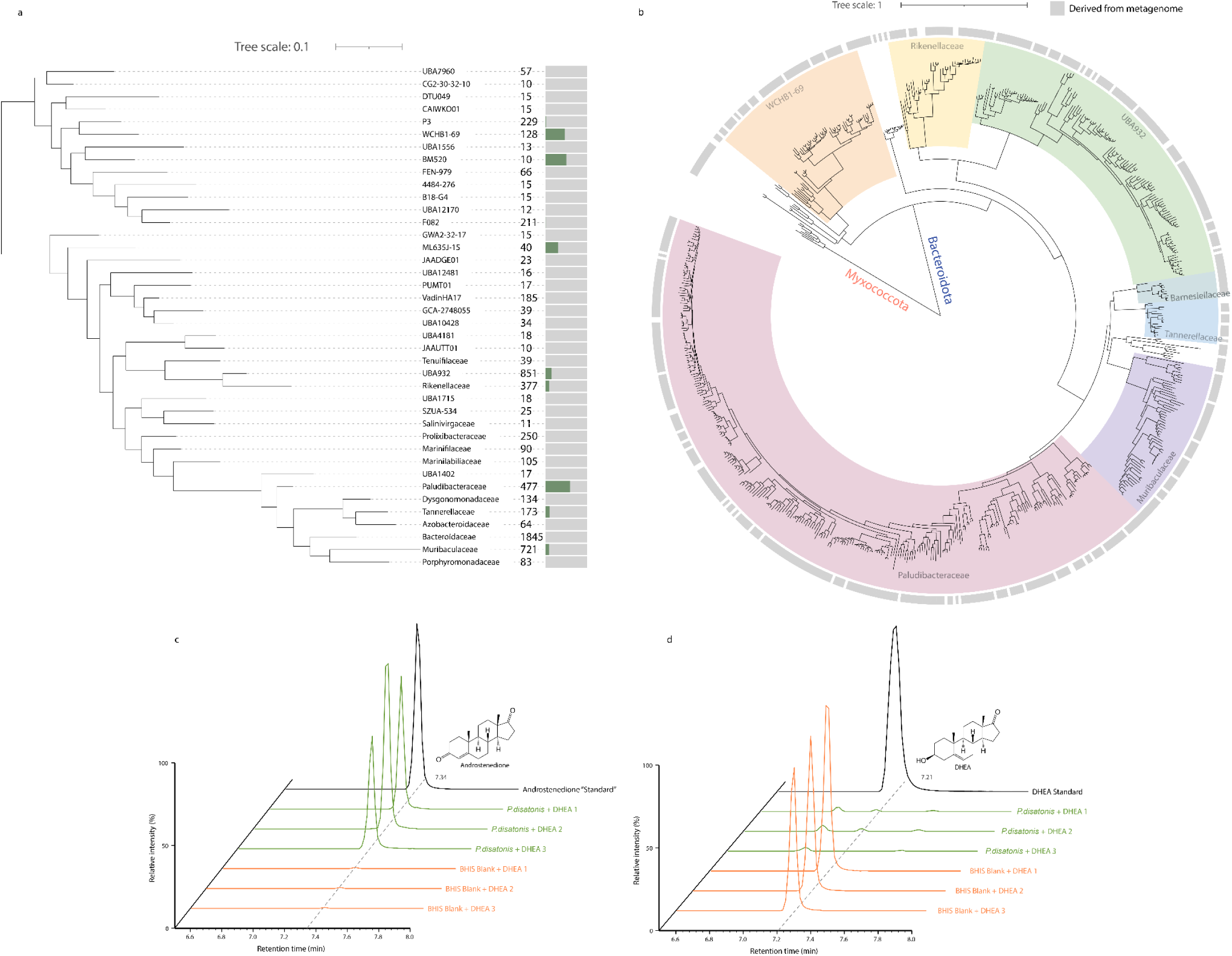
AsiR is primarily distributed in uncultured gut Bacteroidales species. (a) Family-level phylogeny of the order Bacteroidales showing the number of genomes and percentage of species with asiR homologs per family. The family-level tree was generated by pruning the GTDB species tree using the gotree prune command and then collapsing the species by genus. Families with fewer than 10 species were removed. (b) Species tree showing the taxonomic distribution of asiR. Species derived from metagenomes are labeled in grey. The tree shows that the enzyme is mainly distributed among uncultured Bacteroidales species. **(c)** LC-MS chromatogram demonstrating *P. distasonis* (green) oxidized and isomerized DHEA to androstenedione compared to the media control (orange) **(d)** LC-MS chromatogram demonstrating *P. distasonis* (green) has little DHEA left compared to the media control (orange). The androstenedione “standard” is enzymatically produced and validated.

We analyzed the genomes of *asiR*-encoding strains, finding that of the 637 species encoding *asiR*, 548 (86.0%) were metagenome-assembled genomes and the remaining minority from isolated genomes. Additionally, 631 out of 637 species (99.0%) were from animal gastrointestinal tract samples. This indicates that most *asiR*-encoding species are associated with uncultured microbes and *asiR* is primarily enriched in anaerobic, gut host environments. We obtained *Parabacteroides distasonis,* one of the only *asiR*-encoding strains not derived from metagenome-assembled genomes, and confirmed the native species’ ability to oxidize and isomerize DHEA to androstenedione (**Fig. 3c,d**).

### Identifying key catalytic residue in AsiR and 5β-reductase

To identify the key catalytic residues in our enzymes, we first aligned our AsiR AlphaFold3-predicted structure to the closest structural homolog, a previously characterized glucuronic acid decarboxylase (PDB: 8SK0, TM-score: 0.77) and determined a substrate binding pocket for DHEA within AsiR using the active site identified from the reference enzyme^38^ as well as multiple sequence alignment^39^. Using this information, we identified several putative catalytic residues that could interact with DHEA **(Fig. 4a)**. Positions Y246, H276, and R245 were identified as putative catalytic residues and mutant H276A was heterologously expressed in *E. coli* and incubated with DHEA. Significantly diminished substrate conversion was observed in the mutant compared to the native AsiR **(Fig. 4c).**

**Figure 4:**
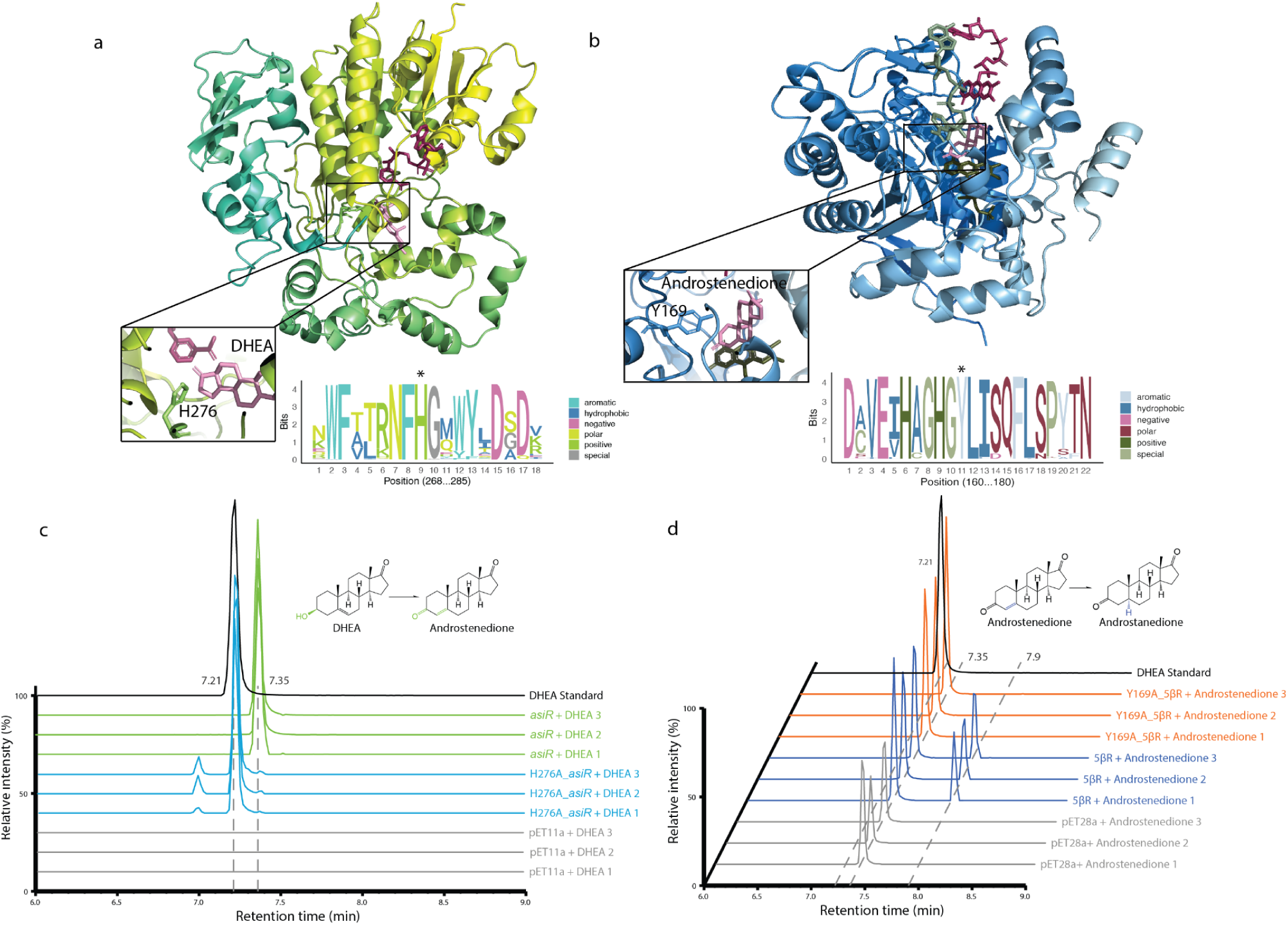
Identification of catalytic residues in AsiR and 5β-reductase. **(a)** AlphaFold-predicted structure of AsiR (gradient green) docked with DHEA (pink) and NAD+ (magenta). Sequence logo showing putative catalytic residue histidine which is highlighted with a star. **(b)** AlphaFold-predicted structure of 5β-reductase (gradient blue) docked with androstenedione (pink), NADH (sage green), and FMN (forest green). Sequence logo showing putative catalytic residue tyrosine which is highlighted with a star. **(c)** LC-MS chromatogram showing biological replicates of *asiR* (green), H276A_*asiR* (blue), and VC (grey) incubated with DHEA. Androstenedione (retention time: 7.35 minutes) was detected in the native *asiR* sample, while conversion was significantly diminished in the H276A mutant compared with the native *asiR* sample. **(d)** LC-MS chromatogram showing biological replicates of 5β-reductase (blue), Y169A_5β-reductase (orange), and VC (grey) incubated with androstenedione. Androstanedione (retention time: 7.9 minutes) was only detected in native 5β-reductase sample.

The structural homology and mutagenesis analyses were repeated with *B. thetaiotaomicron*’s 5β-reductase and an Old Yellow enzyme catalyzing testosterone 1,2-desaturation (PDB: 3GR7, TM-score: 0.90) was identified as the closest structural homolog and used for alignment^40^**(Fig. 4b)**. Positions H164, H167, and Y169 were identified as putative catalytic residues. A Y169A mutant was heterologously expressed in *E. coli* and incubated with androstenedione, as the 5β-reductase does not act on DHEA **(Fig. 5d)**. This mutant showed complete abolishment of catalytic activity, as LC-MS chromatogram shows no androstanedione product was formed compared to native 5β-reductase **(Fig. 4d)**.

**Figure 5:**
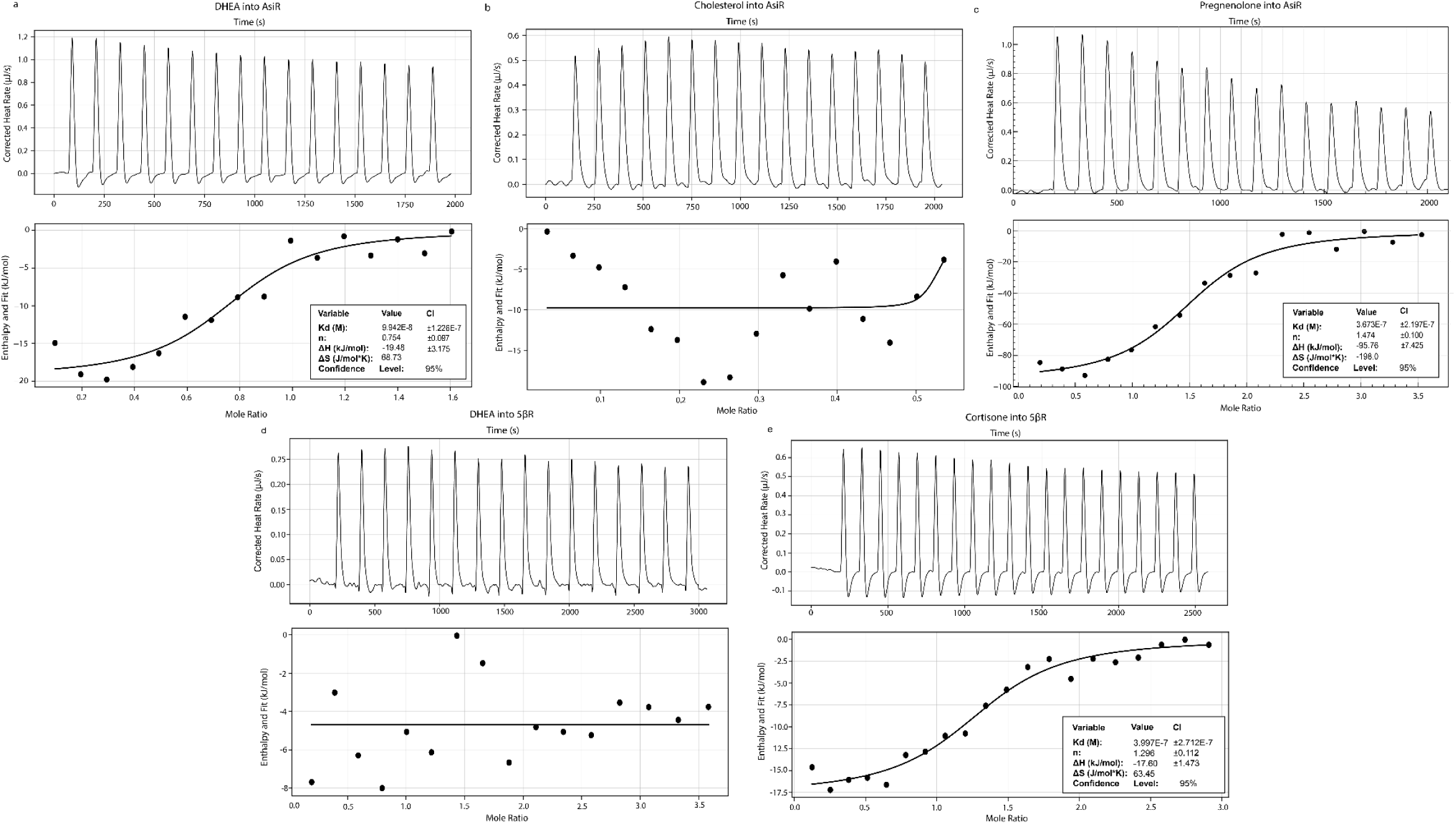
AsiR’s and pathway-relevant enzymes’ substrate specificity. Binding of recombinant AsiR to **(a)** DHEA, **(b)** cholesterol, (**c**) pregnenolone and 5β-reductase to **(d)** DHEA and **(e)** cortisone measured by ITC. The raw heats of binding are depicted in the upper panel and the binding isotherms, integrated using the independent model fitting, are shown on the bottom panel. Recombinant AsiR was in the calorimeter cell, while consistent 3.1 µL of each respective ligand was injected into the cell at 25°C. The concentration of all the binding traces was performed using 50 µM of ligand and 5 µM of protein. The heats of dilution were subtracted from each individual trace and for each trace the thermodynamic parameters plus fitting error were calculated using the NanoAnalyze Software package.

To ensure loss of catalytic activity was not due to protein misfolding, we analyzed wild-type and mutant proteins by circular dichroism (CD). The H276A AsiR mutant and the Y169A 5β-reductase mutant displayed nearly identical spectral distributions, including the characteristic minima at ∼208 nm and 222nm, indicating similar secondary structural compositions **(Fig. S6,7)**. These CD spectra are consistent with predicted tertiary structures for AsiR, which are dominated by α-helices with limited β-sheet content and 5β-reductase, which show external α-helices surrounding an internal β-sheet barrel **(Fig. 4a,b)**. Overall, this suggests that there is no gross misfolding responsible for compromised enzyme catalysis.

To determine if structural similarities were conserved at local environments, we performed tryptophan fluorescence spectroscopy. The H276A AsiR and the Y169A 5β-reductase mutants exhibited emission spectra that overlapped with their respective wild-type proteins, including a tryptophan fluorescence emission maximum (λmax) at 340nm, with no detectable peak shifts **(Fig. S8,9)**. This indicates no localized tertiary structural changes. The λmax suggests the tryptophan residues are present in a moderately hydrophobic environment and slightly solvent-exposed environment^41^, aligned with the AlphaFold predicted structures. These results indicate the mutant protein retains both its overall fold and local integrity, suggesting that changes in catalysis of substrate to product conversion are due to the specific alteration of a catalytic residue and not structural changes.

### Binding studies reveal substrate specificity of AsiR and related pathway enzymes

To further support the involvement and substrate specificity of AsiR and other pathway enzymes, we used isothermal titration calorimetry (ITC) to assess binding interactions between purified, recombinant proteins and substrates. The recombinant proteins’ expression and successful purification were validated by SDS-PAGE. AsiR was titrated with steroid substrates DHEA, cholesterol, and pregnenolone. *B. thetaiotaomicron’*s 5β-reductase was titrated with cortisone and DHEA **(Fig.5)**.

While cholesterol did not bind to recombinant AsiR, DHEA and pregnenolone demonstrated nanomolar binding affinity to AsiR (Kd = 9.942 × 10^-8^ M (fitting error: ± 1.226 × 10^-8^ M)) **and** (Kd = 3.673 × 10^-7^ M (fitting error: ± 2.197 × 10^-7^ M)), respectively **(Fig. 5a-c)**. The AsiR ITC data is supported by the substrate panel in which it depletes DHEA and generates a much higher androstenedione signal than any other Δ5-3β-hydroxysteroids tested (**Fig. S10**). AsiR’s lack of binding to cholesterol may result from steric hindrance generated by the methyl tail present on C17. DHEA contains a ketone on C17 while pregnenolone contains an acetyl side chain, allowing for greater accessibility to the binding pocket. The binding was exothermic between recombinant AsiR and DHEA, indicating binding dominated the trace rather than the breaking of bonds. To ascertain the stoichiometric values (n), we used the independent binding model and found a value of n = 0.754 ± 0.097, one substrate bound to one AsiR enzyme at a single binding site **(Fig. 5a)**.

We also characterized the enzyme catalyzing the second step within the pathway, 5β-reductase from *B. thetaiotaomicron*. The 5β-reductase demonstrated no binding to DHEA but demonstrated sub-micromolar binding to cortisone (Kd = 3.997 × 10^-7^ M, fitting error: ± 2.712 × 10^-7^ M) **(Fig. 5d,e)**. Cortisone was selected as an alternative steroid because, like the proposed substrate androstenedione, it contains the Δ4-3-keto-enone motif targeted by 5β-reduction, allowing us to assess binding to a structurally relevant Δ4-3-ketosteroid. The lack of binding to DHEA supports previous data indicating AsiR was necessary for DHEA to androstenedione conversion **(Fig. 1c, S4**). The binding affinity for cortisone reinforces an additional finding that 5β-reductase catalyzes cortisone conversion **(Fig. S11)**. Although using androstenedione to assess binding would have been best practice, we were unable to obtain an androstenedione standard for ITC experiments. Given that the enzyme binds cortisone, there is evidence that it recognizes the Δ4-3-ketosteroid scaffold. However we acknowledge that this does not by itself establish binding or catalytic activity toward androstenedione.

The binding between the 5β-reductase to cortisone was exothermic and the binding was n = 1.296 ± 0.112 **(Fig. 5d).** To ensure we could truly claim the binding was between one recombinant protein and one ligand, we employed dynamic light scattering (DLS) to ascertain the oligomeric state of the enzyme. The theoretical radius of AsiR was 2.87 nm and the measured hydrodynamic radius was 2.807 nm, indicating recombinant AsiR is present as a monomer in solution^42^ **(Fig. S12).** For *B. thetaiotaomicron*’s 5β-reductase the theoretical radius was 2.75 nm and the measured radius, 2.63 nm, an average of two measurements, also indicating it is present primarily as a monomer **(Fig. S13).**

### Metagenomic data indicates *asiR* is prevalent in healthy human guts but enriched in PMOS

Having established AsiR catalysis of DHEA to androstenedione and its binding affinity to DHEA, we highlighted its role in androgen metabolism and its potential role in host hormone homeostasis. We investigated the distribution and abundance of *asiR* in the healthy adult human gut, using cohorts we previously analyzed and additional samples, which included 1920 samples across 14 studies^17^. Previously, we found that gut bacterial progesterone metabolism genes were prevalent in gut metagenomes from both sexes, with slight enrichment in female gut metagenomes^17^. Given that DHEA is one of the most abundant circulating steroid hormones in both sexes, we hypothesized that *asiR*, unlike progesterone metabolism genes, would be similarly prevalent across both sexes. We found that across all 1920 healthy adult gut metagenomic samples analyzed, 80.4% contained *asiR* and 99.3% contained *5β-reductase.* There was no significant difference between the relative abundance of *asiR* in male and female metagenomic samples (*p* = 0.465), or in *5β-reductase* (*p =* 0.959) and *5α-reductase* (p=0.785) in both sexes **(Fig. 6b,e,h)**. These results indicate that *asiR* and other pathway-relevant genes are prevalent in human gut metagenomes across both sexes and highlights their ubiquitous and core role in gut microbial DHEA and androgen metabolism.

**Figure 6:**
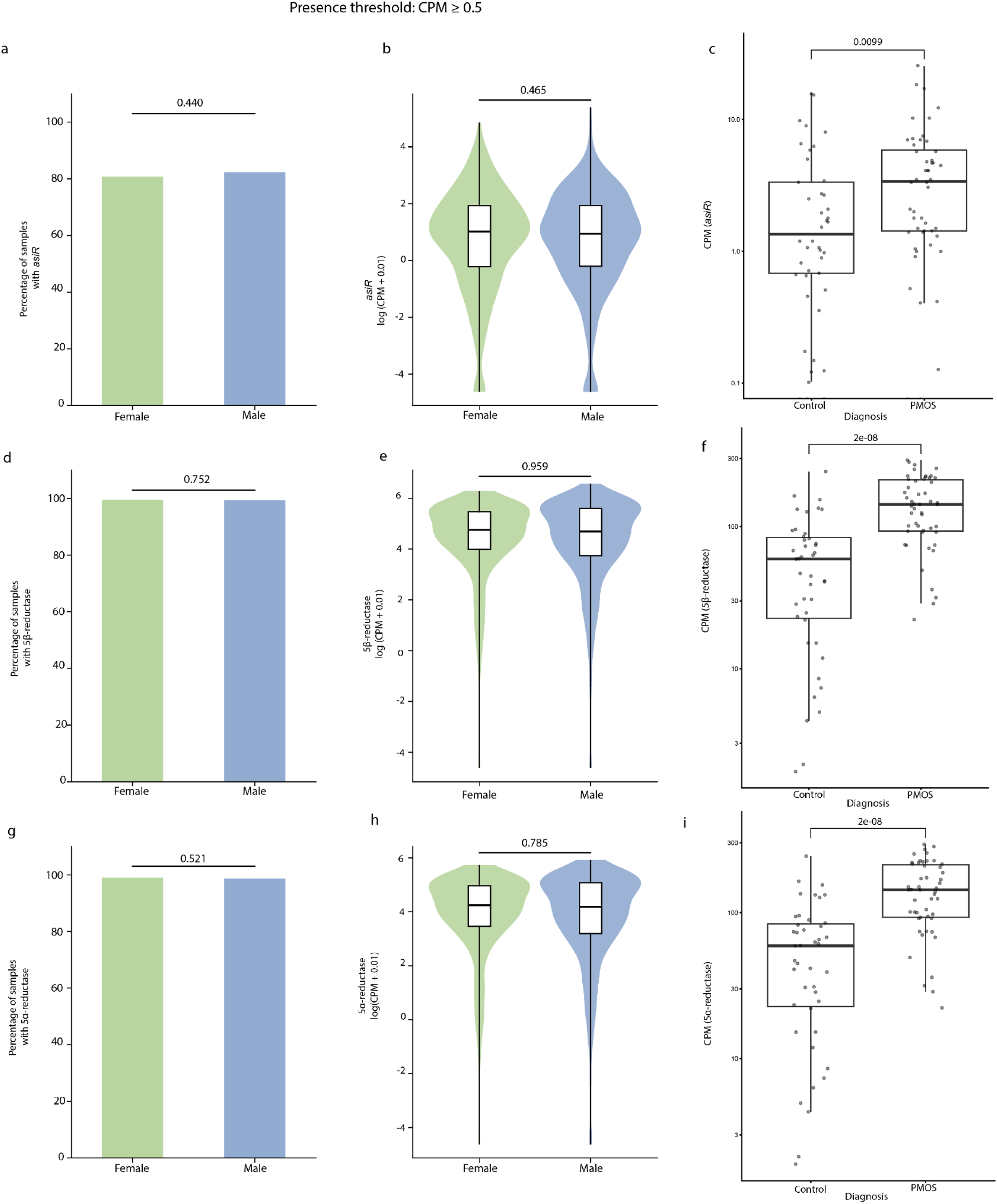
Prevalence of *asiR* in healthy and diseased gut metagenomic samples. Bar plot showing the presence and absence of **(a)** *asiR*, **(d)** 5β-reductase, and **(g)** 5α-reductase in gut metagenomes in male and female-derived samples representing 1920 total samples. Presence was defined as samples with greater than or equal to 0.5 CPM. Violin plots showing the log-transformed counts per million (CPM) mapped to our **(b)** *asiR* database, **(e)** 5β-reductase database, and **(h)** 5α-reductase database. The *p*-value of the Mann-Whitney U tests comparing male and female is shown. Box and scatter plots comparing the CPM of **(c)** *asiR*, **(f)** 5β-reductase, and **(i)** 5α-reductase between PMOS and control samples. The Mann-Whitney U test p-value comparing the control (n = 43) and PMOS (n = 50) is shown.

Studies have reported that circulating DHEA levels and its downstream metabolites are increased in women with polyendocrine metabolic ovarian syndrome (PMOS)^4,43–45^. In addition to excess androgens, gut microbial dysbiosis is well documented in PMOS patients, showing increases in *Bacteroides* but decreases in *Prevotella* abundance compared to healthy controls^46,47^. As such, we hypothesized that *asiR* and related genes may be enriched in PMOS patients and analyzed 43 healthy control and 50 PMOS human gut metagenomes^48^. We compared the normalized read counts between PMOS and control subjects, finding that *asiR* was significantly increased in PMOS (Two-sided Mann-Whitney U test: *p* = 0.0099, W = 740, median = 3.31) compared to the control (median = 1.19). Not only was *asiR* significantly increased in PMOS, but so was *5β-reductase* (two-sided Mann-Whitney U test: *p* = 1.982 × 10^-8^, W = 346) and *5α-reductase* (two-sided Mann-Whitney U test: *p* = 1.982 × 10^-8^, W = 346) **(Fig. 6c,f,i**).

Previous studies found increased abundance of *Bacteroides fragilis, Parabacteroides merdae*, and *Bacteroides xylanisolvens* in PMOS patients, which are all *5β/5α-reductase-*encoding strains^49–51^. *Parabacteroides distasonis* is also enriched in PMOS patients and encodes both *5β-reductase* and *asiR*^50,51^. Additionally, *Alistipes* genus contains many *asiR*-encoding bacteria, which were enriched in a subgroup of patients with PMOS^52^. These findings suggest PMOS-associated changes in gut microbial composition coincide with an increase in genes involved in DHEA-related metabolism and elevated circulating DHEA levels. These microbes may have the ability to utilize DHEA, potentially providing an advantage under conditions with elevated DHEA levels like those present in PMOS patients.

## Discussion

In this study, we identified and characterized AsiR as it pertains to DHEA metabolism by gut microbes, building on previous literature to establish one of the first genetically defined pathways for anaerobic bacterial transformation of this host steroid^53^. The prevalence of *asiR* in the human gut microbiome and its enrichment in PMOS, suggest this pathway may influence host hormone homeostasis and disease, introducing a previously underappreciated layer of regulation in endocrine physiology.

The gastrointestinal tract contains a diverse repertoire of host-derived steroids, including cholesterol, bile acids, DHEA/ DHEA-S, and other steroid hormones^16,54^. DHEA remains one of the most abundant steroids in the gut in healthy individuals, although abundance alone does not establish it as a predominant microbial substrate^16,24^. Our biochemical characterization shows AsiR does not exhibit detectable binding to cholesterol and binds pregnenolone ∼4-fold more weakly than DHEA, which alone was recognized and metabolized by AsiR.

DHEA may provide a selective advantage to *asiR*-encoding microbes by serving as an alternative electron acceptor under anoxic conditions and, because nonsulfated DHEA is lipophilic and passively diffuses across the cell membrane, it may be readily accessible for microbial uptake^55,5657^. Moreover, *asiR* is encoded by a clade of uncultured Bacteroidales, suggesting that *asiR*-encoding microbes may have evolved to metabolize DHEA, potentially exploiting the dominant steroid substrate. Previous studies show microbial deconjugation of DHEA-S promotes enteric reabsorption^58^, while the absence/presence of DHEA in germ-free and conventional mice, respectively, show that the gut microbiome influences the presence of DHEA^16^. However, intestinal steroid metabolism involves both microbial pathways and host enzymes expressed in the epithelial lining of the gut, including 5α-, 5β-, 3α-, and 3β-reductases^11,14,59^. As such, luminal steroid profiles reflect the superadditive catalytic activities of host and microbial enzymes. Our findings identify a previously uncharacterized microbial reaction that may contribute to the broader network of host–microbial steroid metabolism.

Although DHEA exists primarily as a prosteroid, this pathway highlights its microbial conversion to bioactive metabolites including androstenedione, androstanedione, and (3β,5α;3β,5β)-3-hydroxyandrostan-17-one derivatives (**Fig. 2f**), which possess distinct hormonal and immunomodulatory roles^60–63^. Additionally, androstenedione is a key branching metabolite in steroidogenesis that can yield testosterone or dihydrotestosterone by host and gut microbial enzymes^24,64,65^. In women, androstenedione serves as the precursor of 50-60% of their testosterone^1^. Even moderate microbially directed shifts in androstenedione could alter hormonal balance^65^, which is particularly relevant in hyperandrogenic disorders such as PMOS^4,43–45,66^.

Supporting this possibility, a recent study by Qi et al. demonstrated that dietary fiber supplementation increased the abundance of *Bacteroides xylanisolvens* in patients with PMOS, while reducing circulating androgen concentrations. *B. xylanisolvens* was shown to convert androstenedione into coproandrosterone, a hormone metabolite with reduced androgenic activity, providing evidence that gut microbial metabolism can influence bioactive androgen levels^49^. The elevated androgen substrate in PMOS may further amplify microbial metabolism by *asiR*-encoding species, potentially enhancing the production of bioactive androgens within the gut, raising the possibility that the microbiome may both respond to the host endocrine state and contribute to circulating androgenic metabolites.

Whether modulation of AsiR affects circulating steroid hormone levels remains to be tested, but represents a therapeutic target for endocrine health^67^. Several limitations should be considered when interpreting these findings, as work remains to understand the direct contribution of microbes compared to hepatic metabolism. When interpreting the *in vivo* relevance of our findings, it is important to note limitations inherent to *in vitro* studies since *P. bacterium* is currently uncultured. This restricts our functional characterization to MAG-based predictions and heterologous expression. Physiological relevance of AsiR could only be established pertaining to *P. distasonis* and activity and regulation of AsiR remains to be further explored. Furthermore, we characterized AsiR-dependent steroid transformations but we were unable to reliably determine the Michaelis–Menten kinetic parameters, Km and kcat, due to limitations associated with the enzyme assay conditions. Consequently, the catalytic efficiency and substrate affinity of AsiR remain to be quantitatively established. Lastly, our metagenomic samples from healthy individuals are skewed towards Westernized or industrialized populations (80%), and our analyzed PMOS cohort is restricted to one geographical region (China). This indicates that more data are required to generalize our conclusions to the global population.

## Methods

### Anaerobic bacteria culture and incubation

Bacterial strains were obtained from the NIH Biodefense and Emerging Infections Research Resources Repository (BEI), including *Bacteroides thetaiotaomicron* VPI-5482, *Parabacteroides distasonis* ATCC 8503 and *Escherichia coli*, K-12, Strain IM93. The strains were inoculated from glycerol stocks and incubated under anoxic conditions (90% N_2_, 5% CO_2_, and 5% H_2_) at 37°C in an anaerobic chamber (Coy Laboratory Products). *Bacteroides thetaiotaomicron* was grown in 50 mL of liquid brain-heart infusion (BHI) broth (Research Products International, B11000) supplemented with 10µg/mL of sterile-filtered steroid dissolved in ethyl alcohol (EtOH, KOPTEC). *Parabacteroides distasonis* was grown in the brain–heart infusion medium (BHIS) supplemented with yeast extract (0.5%, IBI Scientific, IB49161), hemin at 0.5 mg/mL (Sigma-Aldrich, H9039), maltose at 0.5 mg/mL (Sigma-Aldrich, M5885), cellobiose at 0.5 mg/mL (Sigma-Aldrich, C7252), cysteine at 0.5 mg/mL (Chemscene, CS-W018517) and K1 vitamin at 0.098 mg/L (Cayman Chemical, 21051)^68^. Cultures were anaerobically incubated at 37°C for 24-48 hours prior to the introduction of steroid hormones, and then incubated for an additional 48 hours before chloroform extraction.

### UHPLC-MS analysis of steroid hormones

After incubation, the bacterial cultures were centrifuged at 3,260 ×g for 10 minutes to pellet the cells. The supernatant was then combined with chloroform (4L; Fisher Chemical, 234522) in a separatory funnel for organic extraction. After separation, the chloroform-steroid hormone solution was air-dried under a fan until the chloroform evaporated completely. Subsequently, 1.5 mL methyl alcohol (4L; Fisher Chemical, 232699) was added to the dried samples, which were then vortexed to ensure metabolite resuspension.

The LC-MS samples were analyzed using a Bruker Maxis-II QTOF ultra-high-resolution Q-TOF mass spectrometer coupled with a Waters Acquity I-Class PLUS LC system. Liquid chromatography separation was performed on a Kinetex 2.6 μm F5 100 Å LC Column (100 × 3mm) (Phenomenex,00D-4723-Y0) with mobile phase A (water with 0.1% formic acid) and mobile phase B (acetonitrile with 0.1% formic acid). The gradient program was initially set at 10% B for 2 minutes. The linear gradient was increased to 90% B for 10 minutes, followed by maintenance for 4 minutes, before returning to 10% B for 1 minute, and maintained for 3 minutes. The column was maintained at 40°C, the injection volume was 5 μl, and the flow was set at 0.4 mL/min. Mass spectra were acquired under positive electrospray ionization with an ion spray voltage of 4,500 V. The source temperature (dry gas) was set at 220°C at a flow rate of 5.0 L/min. The LC-MS/MS samples were analyzed using the same machine, column, and gradient program and the collision energy was 35 eV.

Of the fragments displayed on the MS/MS spectra of androstenedione, the m/z 97 fragment has previously been characterized as a protonated 3-methyl-2-cyclopenten-1-one^69^ and the 109 and 123 fragment structures have also been characterized^70,71^. The remaining fragment has not been assigned a structure through a possible fragmentation pathway, but has been assigned a molecular chemical formula^72^. Androstanedione identity was confirmed using LC-MS/MS, as it provided characteristic fragment ions at *m/z* 107.0889, 135.0851, 171.1227, and 253.2015, which are consistent with multiple previously reported spectra (HMDB0000899)(**Fig. S14a,b**)^71^. The 253.1950 ± 0.01 fragment ion is consistent with the loss of two water molecules from the androstanedione ion ([M+H-2H2O] +)^71^. The (3β,5α;3β,5β)-3-hydroxyandrostan-17-one identity was confirmed by LC-MS analysis, with the MS spectrum showing characteristic ions at *m/z* 211.1514, 255.2195, and 273.2299 (MSBNK-Athens_Univ-AU281801)^73^ and the MS/MS spectrum showing fragment ions at *m/z* 107.0901, 147.1229, and 255.2175 consistent with reference spectra (HMDB0000365)**(Fig. S14c,d)**^34,71,74^. The 147.1229 fragment ion is consistent with an A/B-ring cleavage in the steroid core^71^.

All data were visualized using Bruker Compass Analysis software. Mass spectrometric analysis was performed on a Bruker maXis II Q-TOF instrument controlled by Bruker otofControl (v5.2) and Bruker HyStar (v5.1.8.1). Extracted ion chromatograms were generated at theoretical [M+H] ⁺ m/z values using ±0.05 Da tolerance for chromatographic profiling and 10 ppm for targeted detection. Data processing was performed in Python (v3.10.12) using pyOpenMS (v3.1.0)^75^, pyteomics (v4.7.5)^76^. LC-MS/MS spectral ID profiles were visualized using mzmine^77^.

### Targeted GC–MS analysis of DHEA metabolites from heterologous expression assays

#### Sample preparation

Samples were kept on ice throughout processing. A 200-µL aliquot of the methanolic extract was transferred to a GC vial and dried under a gentle stream of nitrogen.

Dried extracts were derivatized by resuspension in 80 µL of freshly prepared methoxyamine hydrochloride in pyridine (20 mg/mL), mixed vigorously for 5 min and incubated for 2 h at 50 °C (methoximation), followed by addition of 80 µL of MSTFA and incubation for a further 1 h at 50 °C (trimethylsilylation) immediately prior to GC–MS analysis. Ribitol served as an extraction/derivatization control and was not used for quantification.

#### Calibration standards

Individual analytical standards were prepared as 10 mg/mL stocks in chloroform:methanol (2:1, v/v) and combined into a working mixture at 100 µg/mL, which was serially diluted (alternating 1:1 and 1:5) to yield an eight-point external calibration series (0, 0.1, 0.5, 1, 5, 10, 50 and 100 µg/mL). A 200-µL aliquot of each level was dried and derivatized identically to the samples. Each acquisition batch included its own full calibration series, interspersed reagent blanks, and pooled-QC injections.

#### GC–MS analysis

Derivatized extracts (1 µL) were injected in split mode (10:1 split ratio; split flow 15 mL/min; septum purge 1 mL/min) with the inlet at 250 °C on an Agilent 8890 GC coupled to an Agilent 7200B quadrupole time-of-flight (Q-TOF) mass spectrometer (MassHunter GC/MS acquisition). Separation was performed on an Agilent VF-5ms capillary column (30 m × 0.25 mm i.d. × 0.25 µm film; CP8944) with helium carrier gas at a constant flow of 1.5 mL/min. The oven was held at 185 °C for 1 min, ramped at 10 °C/min to 310 °C (held 3 min), then at 25 °C/min to 340 °C (held 7 min), for a total run time of 24.7 min; the transfer line was held at 280 °C. The mass spectrometer was operated in electron ionization (EI) mode at 70 eV with the ion source at 230 °C; full-scan (MS1) spectra were acquired in centroid mode over m/z 50–500 at 5 spectra/s following a 2-min solvent delay.

#### Data processing and quantification

Raw instrument files (.D) were converted to mzML (msconvert/ProteoWizard), and each analyte was extracted as a full-scan chromatogram at its retention time within a per-compound tolerance window, empirically re-centered for each acquisition batch to account for instrument drift, using two characteristic ions per compound at a mass tolerance of approximately 0.05–0.07 Da. Quantification used log-transformed external calibration curves (linear or quadratic fit selected per compound) built from the eight-point calibration series, with limits of detection and quantification derived directly from each curve’s fitted slope and residual noise at the lowest standard. Peak extraction, calibration fitting, and concentration calculation were carried out with an in-house Python/R pipeline (Arome Science Inc., https://www.arome-science.com/metabolomics/scaling-gc-ms-data-analysis/) run in targeted, full-scan (MS1) mode. Each batch was quantified against its own calibration series; reported concentrations are µg/mL of extract and are not normalized to sample mass or volume.

#### RNA extraction and reverse transcriptase (RT) PCR

*Bacteroides thetaiotaomicron* VPI-5482 bacterial culture was inoculated from a glycerol stock incubated in the anaerobic chamber for 40 hours. Five mL of cells were spun down inside the chamber at 1800 xg for 10 minutes. After removing the cell pellet from the chamber, cells were resuspended in 600 µL of DNA/ RNA protection reagent, 100 uL of lysozyme (25 mg/mL stock) dissolved in Tris EDTA buffer, and 20 µL of proteinase K (NEB, P8107S). The mixture was vortexed briefly and incubated at 25°C for 10 minutes. The sample was transferred to a gDNA removal column and sample RNA was isolated using Monarch RNA Extraction Kit (NEB, T2010S; now discontinued, replaced by NEB, T2110L) per manufacturer’s instructions. Sample underwent DNAse treatment steps that were considered optional, and the final RNA product was eluted using nuclease-free water. Using a cDNA synthesis kit (APExBIO, K1581), the RNA was denatured at 70°C and subsequently placed on ice. The reaction mixture was added to the RNA and the reaction took place beginning at 25°C for five minutes, 42°C for one hour, and then enzymes were inactivated at 80°C for five minutes. The product was used immediately for a PCR reaction using primers designed to cover the junctions between the different genes **(Fig. S1).**

#### Cloning and transformation of expression constructs

Genes of interest, including *5α-reductase, 5β-reductase, 3β-HSDH*, and operon from *B. thetaiotaomicron*, *00810* (5α-reductase)*, 00809* (5β-reductase)*, 00811* (3β-HSDH), operon, and *00807* (3β-HSD/Δ⁵–⁴ isomerase) from *P. bacterium* and 3β-HSD/Δ⁵–⁴ isomerase mutant H276A were synthesized (GenScript, Piscataway, NJ, USA). *B. thetaiotaomicron 5β-reductase* mutant Y169A was PCR-amplified from genomic DNA (GenScript, Piscataway, NJ, USA). PCR amplification was performed using OneTaq Master Mix (NEB, M0482) with primers designed in SnapGene and ordered from GeneWiz (**Extended Data 1**).

Plasmid backbones used pET28a(+) (Addgene, 69864-3) and pET11a (Addgene, 69436-3). Construct-specific cloning strategies were selected based on the expression needs and compatibility with downstream applications. The constructs were transformed into chemically competent *E. coli* strains according to the manufacturer’s instructions: NEB T7 Express lysY/Iq (NEB, C3013I) for pET28a(+) and pET11a vectors. Transformed cells were plated on LB agar containing the appropriate antibiotics: 100 μg/mL carbenicillin for pET11a constructs or 50 μg/mL kanamycin for pET28a(+) constructs. Colonies with the recombinant plasmids were verified using Oxford Nanopore sequencing (Plasmidsaurus).

#### Site-directed mutagenesis

The *Bacteroides thetaiotaomicron* VPI-5482 amplified and the cloned *5β-reductase* gene from T7 Express *lysY* Competent *E. coli* was used as template for the mutagenesis. Using SnapGene, top and bottom strand primers were designed with desired mutations, flanked by bases of annealing template **(Extended Data 1)**. Primer quality was assessed using The Sequence Manipulation Suite^78^. Mutated genes were amplified off genes from plasmid extracted samples and products were verified using DNA gel electrophoresis. Products were DpnI (NEB, R0176S) digested to remove parent, unmutated strand and resulting amplification product was transformed into T7 Express *lysY* Competent *E. coli*. Colonies with recombinant plasmids were verified using Oxford Nanopore sequencing (Plasmidsaurus).

#### Gene testing in transformed *E. coli* cultures

Transformed *E. coli* strains were cultured by inoculating glycerol stocks derived from agar colony plates into 250 mL of Luria-Bertani (LB) media (Sigma-Aldrich, L3022-1KG) supplemented with either 50 μg/mL kanamycin or 100 μg/mL carbenicillin (Chem-Impex, 001453-230228 & Bio Basic, Q3030310). The cultures were shaken aerobically at 37°C for 18 hours. Then the bacterial cells were harvested by centrifugation at 1800 ×g for 10 minutes and transferred to an anaerobic chamber. The cell pellet was resuspended in 100 mL of LB media containing 50 μg/mL kanamycin or 100 μg/mL carbenicillin and 400 µM IPTG to induce the expression of the cloned genes. The strains were incubated anaerobically with tested steroid at 37°C for 24 hours prior to chloroform extraction. Incubations measuring a single steroid conversion used a steroid concentration of 10 µg/mL and identical incubation times to ensure comparability. Experiments comparing different steroid substrates used a final steroid concentration of 1 µM. Cholesterol samples were prepared using the lysate assay described in our previous publication^23^.

#### Homology and the identification of catalytic residues

The predicted structure of AsiR from *P. bacterium* (NCBI accession: GCA_017508305.1) was modeled using AlphaFold3^79^ with the ligands DHEA (CID: 5881) and NAD+ (CID: 170855691). The predicted structure of 5β-reductase from *Bacteroides thetaiotaomicron VPI-5482* (NCBI accession: GCA_014131755.1) was also modeled using AlphaFold3, including enzyme interactions with the ligands androstenedione (CID: 6128), FMN (CID: 643976), and NADH (CID: 439153). The predicted structures were input into FoldSeek^80^. We identified putative catalytic residues by aligning our AlphaFold3-predicted structures to their respective homologous structures identified using FoldSeek. The catalytic residues from homologs were reported in their respective papers and used as a starting point to identify putative catalytic residues. We searched for homologs of *P. bacterium* AsiR and *Bacteroides thetaiotaomicron* 5β-reductase in GTDB reference genomes with bit scores of at least 450 and 250, respectively, using DIAMOND v2.2.1 to obtain an initial pool of sequences and aligned them with MUSCLE (v5.1), and then constructed a phylogenetic tree using FastTree 2.1.11. For both enzymes, we selected a monophyletic clade of Bacteroidales bacteria that were distant from the other sequences, which we designated as the final list of homologs (AsiR: 637 sequences, 5β-reductase: 1814 sequences). For each enzyme family, the sequences were aligned with MUSCLE v5 to validate the conservation of the catalytic residues (H276 and Y169, for AsiR and 5β-reductase, respectively). The AsiR-encoding species tree was generated by pruning the GTDB species tree using the gotree prune command^81^. These results were then experimentally verified using site-directed mutagenesis, gene synthesis, and heterologous expression in *E. coli* cultures.

#### Protein purification

*E. coli* strains transformed with 5β-reductase and AsiR were grown aerobically in LB media containing 50 µg/mL kanamycin overnight at 37 °C. A five mL overnight culture was used to inoculate 500 mL of fresh LB, and cells were grown to an OD₆₀₀ of ∼0.4. 5β-reductase expression was induced with 100 µM IPTG and L-arginine and the cultures were incubated overnight at 16°C. AsiR expression was induced with 400 µM IPTG and the cultures were incubated overnight at 16°C. The cells were harvested by centrifugation at 3,260 ×g and the supernatant was discarded. 5β-reductase pellets were stored at –20 °C, then thawed on ice and resuspended in lysis buffer, 20mM Tris, 0.2 M NaCl, 20 mM BME at a pH 8.5, while AsiR pellets were frozen and resuspended in 0.1M sodium phosphate, 0.2M NaCl, 20mM BME at a pH: 6.5. Both buffers were supplemented with lysozyme (Sigma-Aldrich, L6876-1G), benzonase (Sigma-Aldrich, E8263-5KU), and protease inhibitor (Sigma-Aldrich, 04693124001).

Cells were lysed by sonication at 4 °C using a Branson 550 sonicator at 40% amplitude, 15 seconds on/off pulses for a total of three minutes. Lysates were clarified by centrifugation at 14,000 × g for 10 minutes, and the supernatant was filtered through a 0.22 µm PES syringe filter (Celltreat, 229746). The filtered AsiR lysate was buffer switched to 20mM Tris, 0.2M NaCl, 5% glycerol w/v, 20mM BME at a pH: 8.5 and loaded onto an HiTrap™ Q HP Column (Cytiva, 17115301). The target protein was eluted with a buffer containing 1M NaCl at a gradient. The 5β-reductase lysate was loaded onto a HisTrap™ excel Column (Cytiva, 17371205) and eluted using a linear gradient elution of 20mM Tris, 0.2M NaCl, 0.2M Imidazole, 5% glycerol w/v, and 20 mM BME (pH:8.5).

Eluted 5β-reductase was concentrated into 20mM Tris, 0.2 M NaCl, 20 mM BME (pH 8.5), while AsiR was concentrated into 0.1 M sodium phosphate, 0.2 M NaCl, 5% glycerol w/v, and 20 mM BME (pH 6.5) using Amicon Ultra centrifugal filters (30 kDa MWCO, Millipore Sigma, MPE030025; 10 kDa MWCO, Millipore Sigma, MPE010025). Expression of recombinant 5β-reductase and AsiR were confirmed by SDS-PAGE analysis prior and after purification.

#### Isothermal titration calorimetry

Protein stocks were concentrated to the desired concentrations in their respective buffers. All compounds tested in the ITC assays were prepared in the same buffer. Most ligands required additional preparation to ensure solubility: DHEA, cholesterol, and pregnenolone were suspended in 100% DMSO at 10 mM concentration in vials and shaken at room temperature for 48 hours before being diluted to working concentrations of 50-100 µM and diluted DMSO concentration to 5% v/v (AG Scientific, C-1019). The same process was repeated for cortisone and DHEA using a Tris buffer (previously used for 5β-reductase). All the protein and ligand solutions were degassed prior to use.

ITC experiments were performed at 25 °C using a TA Instruments Nano ITC instrument. DHEA (APExBIO, B1375), cholesterol (Millipore Sigma, 57-88-5), pregnenolone (Selleck Chemicals, S1914) and cortisone (Cayman Chemical, 20739) were assayed using standard titrations with the ligand in the syringe and the protein in the cell. The ligand was injected into 3.1 µL aliquots at 120-second intervals with a stirring speed of 150 RPM. Heats of dilution were subtracted, and the data were analyzed using NanoAnalyze software (TA Instruments, v3.7.0). Binding curves were generated to calculate the enthalpy change (ΔH), entropy change (ΔS), stoichiometry (n), and dissociation constant (Kd) based on the best-fit binding models. Independent binding models were used for all ligands: DHEA, cholesterol, pregnenolone, and cortisone. Individual protein and ligand concentrations are explained in the figure captions.

#### Anaerobic growth curve

To mitigate the inability to obtain androstenedione, *E. coli* heterologously expressing AsiR was placed in the anaerobic chamber and DHEA was added at a final concentration of 1 µg/mL to enzymatically produce androstenedione. The conversion of DHEA to androstenedione was confirmed by LC-MS analysis. After incubation, the cells were pelleted, and the supernatant was extracted using chloroform. The organic layer was dried and resuspended in ethanol for the growth experiment.

*B. thetaiotaomicron* was grown anaerobically for 30 hours prior to the growth assay to obtain cells in the exponential phase. The growth kinetics were assessed in a 96-well plate (Celltreat, 229591) within the anaerobic chamber using a Byonoy Absorbance 96 (Byonoy, Germany). Biological triplicates were prepared in four conditions, including a control and three experimental conditions. The BHI media alone, BHI inoculated with *B. thetaiotaomicron* stock, *B. thetaiotaomicron* with androstenedione, and *B. thetaiotaomicron* with DHEA. Androstenedione and DHEA were added at 1 µg/mL, and all reactions were carried out at 200 µL volumes. The optical density at 600 nm (OD₆₀₀) was obtained every 5 minutes (300 seconds) over a 36-hour (2,160 minutes) period. Growth curves were BHI media subtracted and analyzed for growth rate using *Rstudio* (version 2024.04.2+764)^82^.

#### Profiling of *asiR* in metagenomic samples

We assessed the prevalence of *asiR* in human guts by analyzing 1920 healthy adult shotgun metagenomic stool samples and compared the abundance of *asiR* in PMOS using 50 PMOS and 43 controls (**Extended Data 5**). Each metagenome was downloaded from SRA and adapter sequences were trimmed from the reads using Trim-Galore with default settings. The reads were then mapped to the human reference genome (assembly T2T-CHM13v2.0) and potential human contaminant reads were removed using Samtools (version 1.23). The quality-trimmed reads were aligned to our *asiR* database consisting of 637 homologs using Bowtie2 (version 2.5.3). For the biosamples associated with multiple runs, the mapping counts for each gene were summed across all runs for each sample. Only biosamples with at least one million reads summed across runs post quality-trimming were further analyzed. Read mapping was then normalized to a count per million (CPM) value for each gene by dividing the number of mapped reads by the total reads and multiplying the value by one million. If *asiR* had a CPM greater than 0.5 in a sample, it was present in that sample (**Extended Data 2**). The process was repeated, assessing for prevalence of *5α-reductase* and *5β-reductase* in stool samples (**Extended Data 3;Extended Data 4**). The relative abundances of *asiR*-encoding species were computed for each 1920 adult shotgun metagenomic sample using sylph v1.0.0^83^. Spearman’s correlation coefficients for *asiR*-encoding species relative abundance and *Bacteroides* relative abundance were calculated using the cor.test function in R (v4.5.0).

## Data Availability

The authors confirm that the data supporting the findings of this study are available within the article and its supplementary materials. All genomic data is available at the GTDB: https://doi.org/10.1093/nar/gkaf1040. All metagenomic data analyzed in this study are publicly available and the accession numbers are available under Extended Data 5.

## Code availability

Relevant code for this study is publicly available at the following GitHub repository: https://github.com/nlm-irp-jianglab/asir-bioinfo.

## Author Statements

### Author Contributions

X.J., B.H., and G.A. contributed to the conceptualization of the study. G.A. developed the methodology and performed validation. Formal analysis was conducted by A.K.J., X.J. and G.A., while investigation was carried out by G.A. and A.K.J. Data curation was performed by A.K.J. and X.J. The original draft of the manuscript was written by G.A., A.K.J., and K.D.T., with subsequent review and editing by K.D.T., M.G., D.B., A.G., D.G., G.A., A.K.J., X.J., and B.H. Visualization efforts were led by G.A., X.J., and A.K.J. Supervision was provided by Y.L., B.H. and X.J.

## Acknowledgments

This study utilized the computational resources of the NIH HPC Biowulf cluster. (http://hpc.nih.gov).

