## Supplemental Information for "Dehydroepiandrosterone, one of the most abundant steroids in the human body, is metabolized by the gut bacterial enzyme AsiR"

### Dihydroepiandrosterone, the second most abundant steroid in the human body, is metabolized by gut bacterial enzyme AsiR


**Authors:**

Gabriela Arp[1,2], Angela K. Jiang[1,2], Apostolos Gittis[3], Maggie R. Grant[1], Daniel Bloor[3], David Garboczi[3], Keith Dufault-Thompson[2], Yue Li[4], Brantley Hall[1,4*], Xiaofang Jiang[2,*]

**Affiliations:**

[1]Department of Cell Biology and Molecular Genetics, University of Maryland, College Park, College Park, Maryland, USA

[2]National Library of Medicine, National Institutes of Health, Bethesda, Maryland, USA

[3]Structural Biology Section, Research Technologies Branch, National Institute of Allergy and Infectious Diseases, National Institutes of Health, Bethesda, Maryland, USA

[4]Center for Bioinformatics and Computational Biology, University of Maryland, College Park, College Park, Maryland, USA

[*]Corresponding authors: brantley@umd.edu, xiaofang.jiang@nih.gov

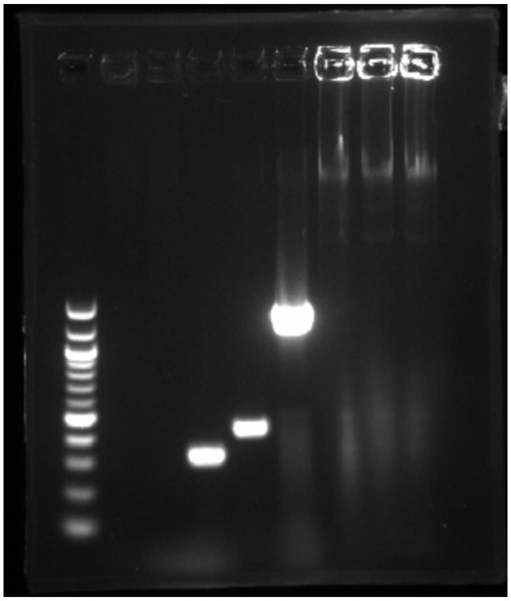

**Figure S1: Polymerase chain reaction of cDNA demonstrates genes exist as an operon.** Ethidium bromide gel visualizing experimental products of a Phusion polymerase PCR compared to controls. From left to right; 100bp DNA ladder, negative control *C. innocuum* gDNA with RNA_5bR_HSDH_junction primers, negative control *C. innocuum* gDNA with RNA_5aR_5bR_junction primers, *B. thetaiotaomicron* cDNA with RNA_5bR_HSDH_junction primers, *B. thetaiotaomicron* cDNA with RNA_5aR_5bR_junction primers, and positive control Lambda DNA with 1.3 kb primers. The remaining three wells are empty.

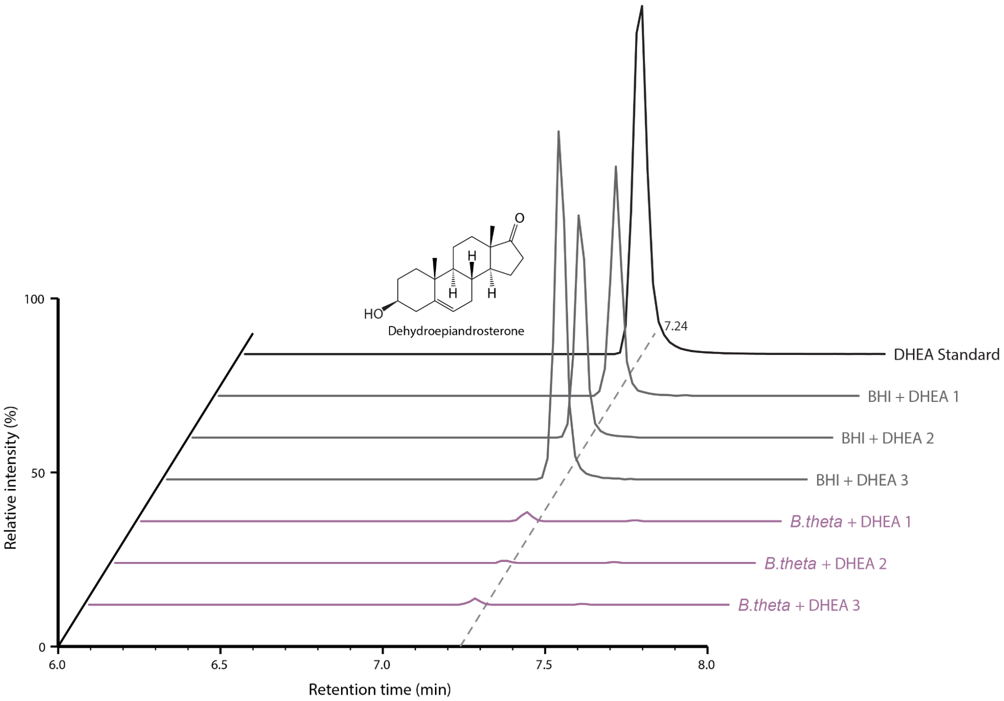



**Figure S2: *B. thetaiotamicron* metabolizing DHEA into an unresolved metabolite.** LC-MS chromatogram illustrates the three biological replicates of experimental condition, *B. theta* incubated with DHEA (dark blue), compared to the control, BHI with DHEA (blue). The DHEA standard is in grey. The x-axis signals the retention time in minutes, while the y-axis shows the relative intensity of the metabolite. The retention time for androstenedione (verified through LC-MS/MS) is shown in the chromatogram with a grey dotted line, alongside its structure, for comparison.

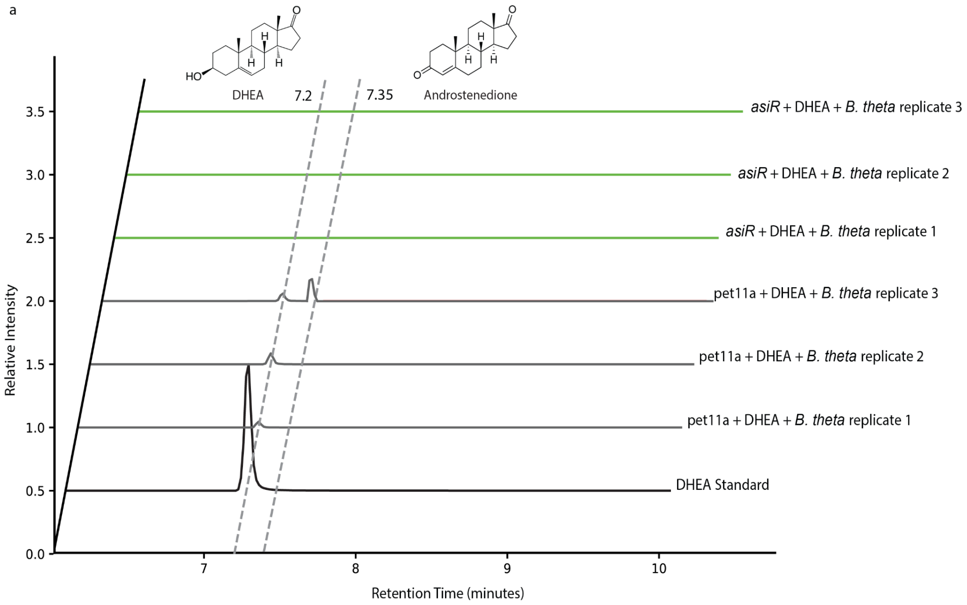



**Figure S3: Depleting DHEA and androstenedione.** LC-MS chromatograms, upper and lower panels, illustrate the three biological replicates of experimental condition, *asiR* incubated with DHEA and the metabolite, androstenedione, undergoing a secondary incubation with *B. thetaiotamicron*, compared to the control of pet11a with DHEA and the secondary incubation with *B. thetaiotamicron.* The DHEA standard is shown in blue. The upper panel with the DHEA retention time, shows us DHEA was depleted completely in the experimental condition compared to the control. The lower panel with the androstenedione retention time, shows us that androstenedione was not generated as a result of the incubation.

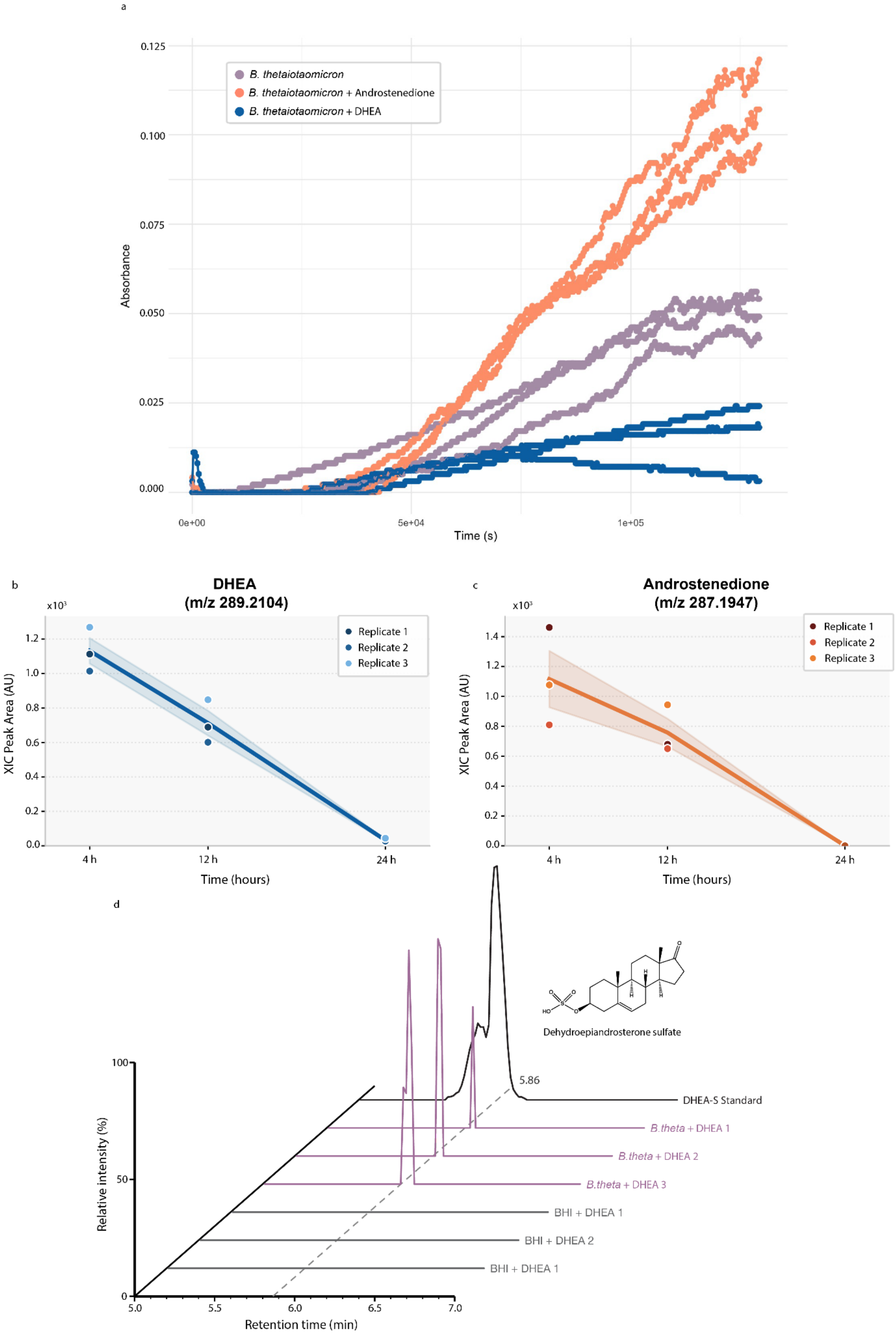



**Figure S4: Growth curve demonstrates faster growth in presence of androstenedione. (a)** The trace shows data from a kinetic growth curve in an anaerobic chamber using the Byonoy Absorbance 96 plate reader set to a wavelength of 600 nm. Each experimental condition was performed in biological triplicates and the data has been corrected for media absorbance. Data for each condition was collected every five minutes over a time span of 36 hours. *B. thetaiotaomicron* alone is shown in purple, *B. thetaiotaomicron* with androstenedione is shown in orange, and *B. thetaiotaomicron* with DHEA is shown in blue. Data is visualized using R in Rstudio. Line graphs showing the depletion of **(b)** DHEA (blue) and **(c)** androstenedione (orange) over time by *Bacteroides thetaiotamicron* measured by LC-MS and extraction ion chromatogram peak are integrated to show the area under the curve. Each biological replicate is shown as a point on the graph and the mean is the highlighted region among the replicates. (d) LC-MS chromatogram, illustrating the three biological replicates of experimental condition, *B. thetaiotamicron* incubated with DHEA (purple) compared to the control BHI with DHEA (grey).

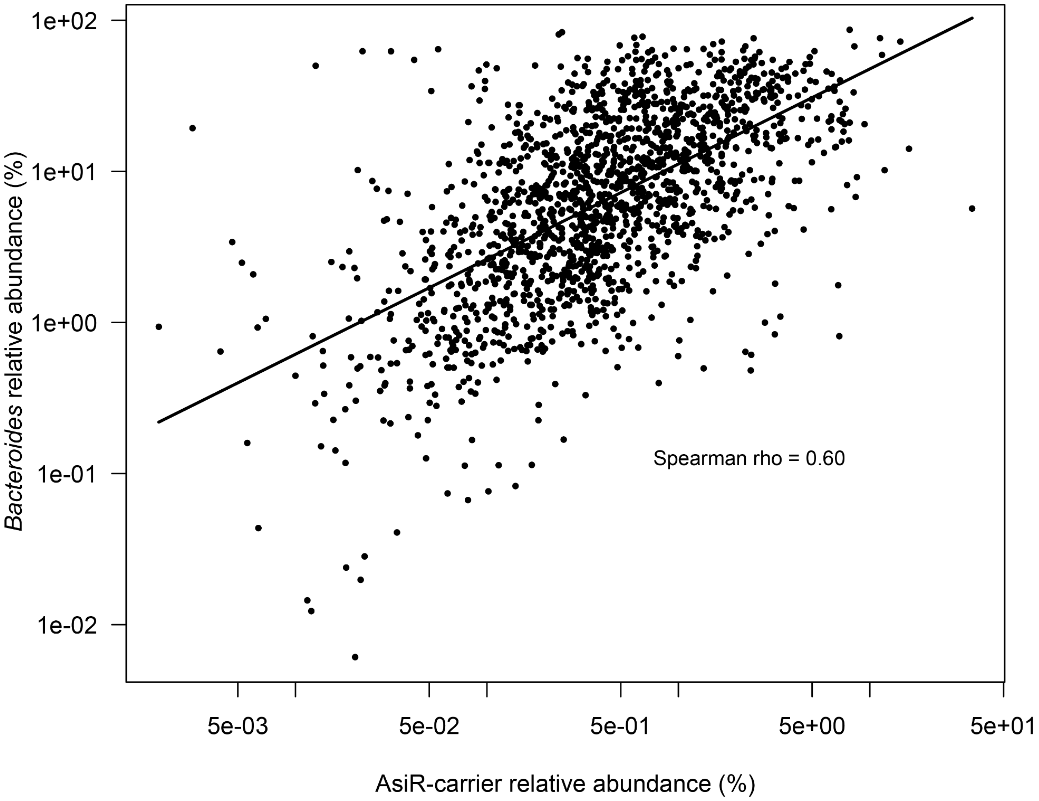


**Figure S5: Correlation between relative abundances of AsiR-carrier and *Bacteroides* species.** Scatter plot showing the correlation between the relative abundance of *asiR*-encoding bacteria and the relative abundance of *Bacteroides* across samples. Each point represents an individual sample (n = 1,920). Both axes are displayed on a logarithmic scale. A positive correlation was observed between *asiR*-endocing and *Bacteroides* relative abundances (Spearman's $\rho = 0.60$), indicating a moderate positive association between the two variables.

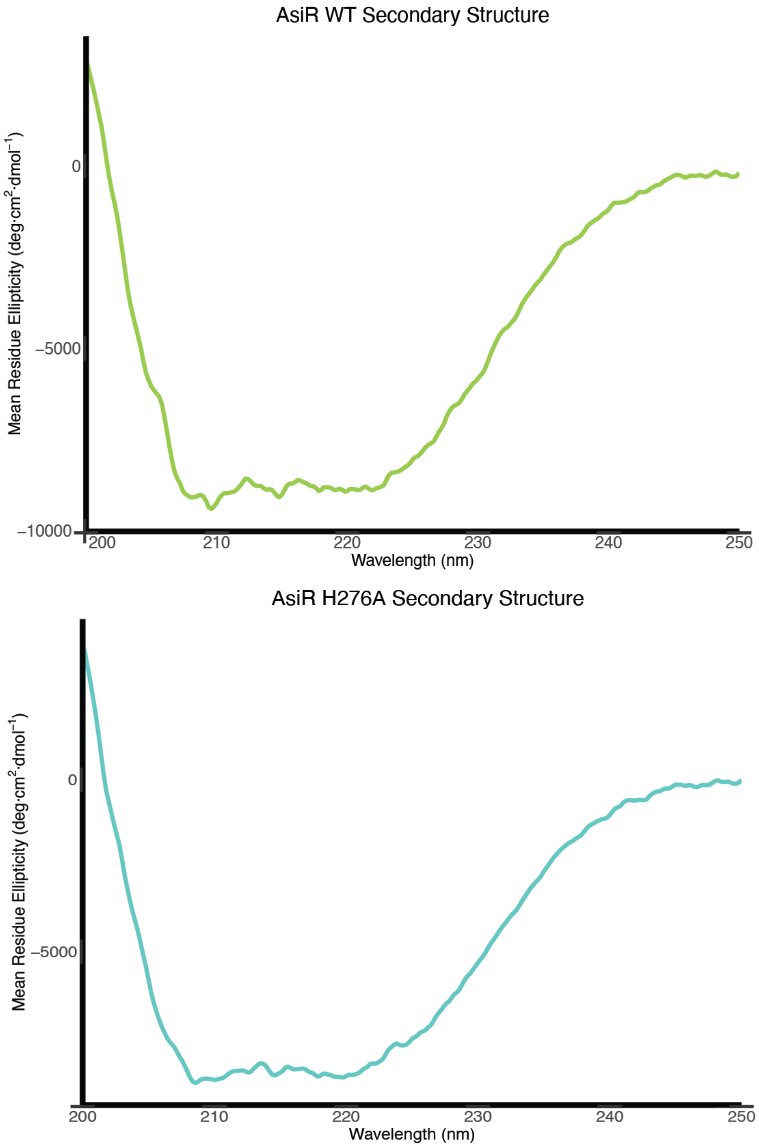



**Figure S6: Conserved secondary structure between the wild type AsiR and mutant.** The circular dichroism (CD) spectra demonstrates the mean residue ellipticity of the proteins (y-axis) between 200 and 250 nm (x-axis), collected every 0.5 nm. The protein was suspended in the CD buffer (0.1mM $NaPO_4$, 50mM NaCl, pH:6.5) and the trace has been buffer-corrected. The wild type AsiR is depicted in green, while the mutant H276A AsiR is shown in blue.

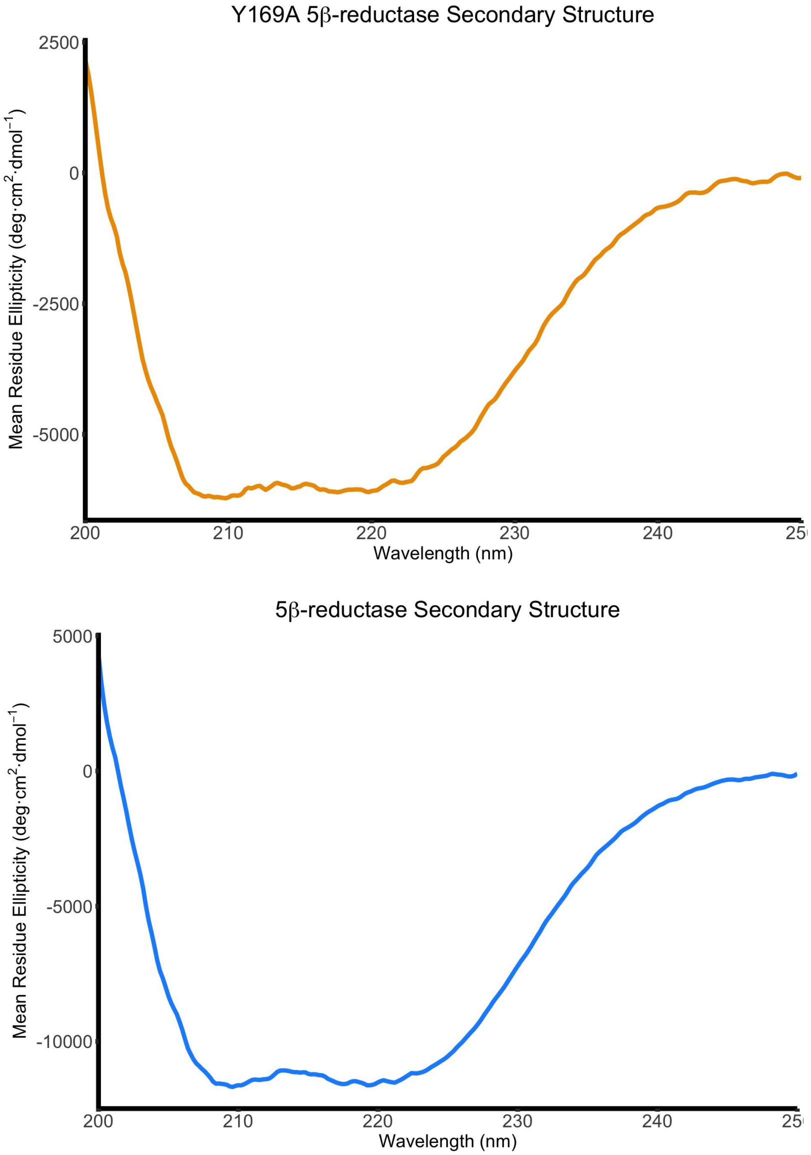


**Figure S7: Conserved secondary structure between the wild type 5β-reductase and mutant.** The circular dichroism (CD) spectra demonstrates the mean residue ellipticity of the proteins (y-axis) between 200 and 250 nm wavelengths (x-axis), collected every 0.5 nm. The protein was suspended in the CD buffer (20mM Tris, 50mM NaCl, pH:8.5) and the trace has been buffer-corrected. The wild type 5β-reductase is depicted in orange, while the mutant Y169A 5β-reductase is shown in royal blue.

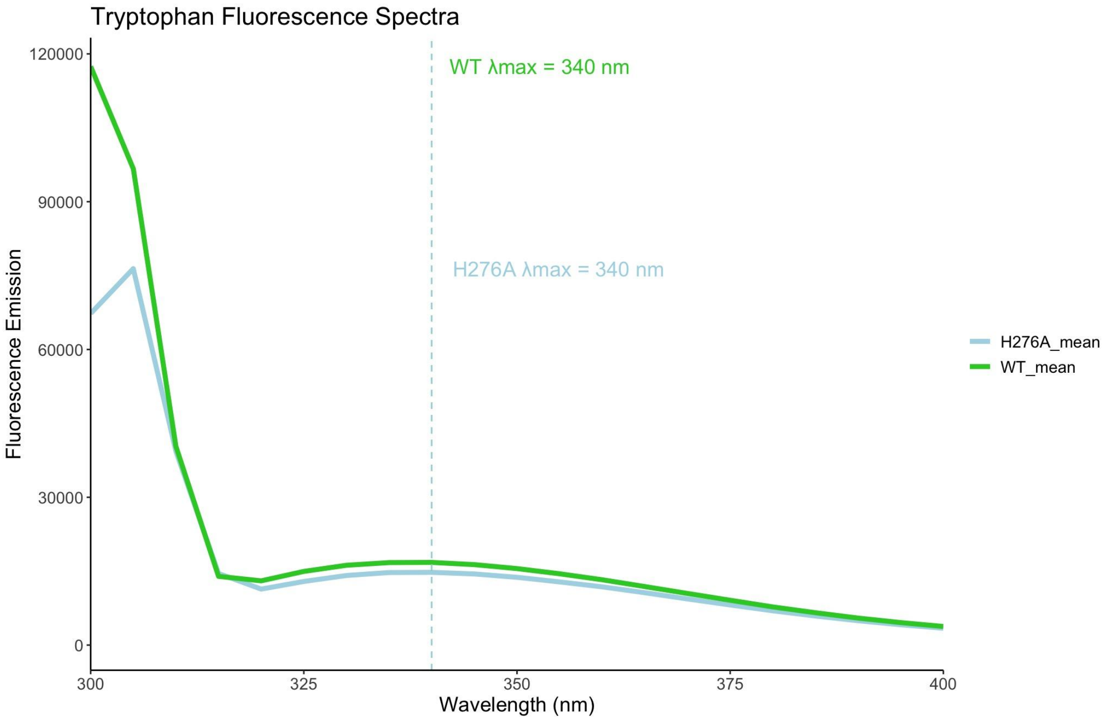


**Figure S8: Tryptophan emission spectra show conserved local environments in AsiR.** The trace shows spectral data measured on a Spectra Max Pro set to an excitation wavelength of 295 nm and emission wavelength from 300 to 400 nm with an interval of 5 nm. Data for each condition was collected continuously at 25°C with 120 seconds of shaking prior to the first measurement. Each experimental condition was performed in biological triplicates alongside a triplicate buffer measurement (not pictured) (0.1M $NaPO_4$, 0.2M NaCl, pH: 6.5) used to correct for the background. *P. bacterium* wild type AsiR is shown as a mean of three replicates in green, while the H276A mutant of AsiR is shown as a mean of three replicates in light blue. Both emission spectra include a respective vertical, dotted line indicating the maximum peak of the curve.

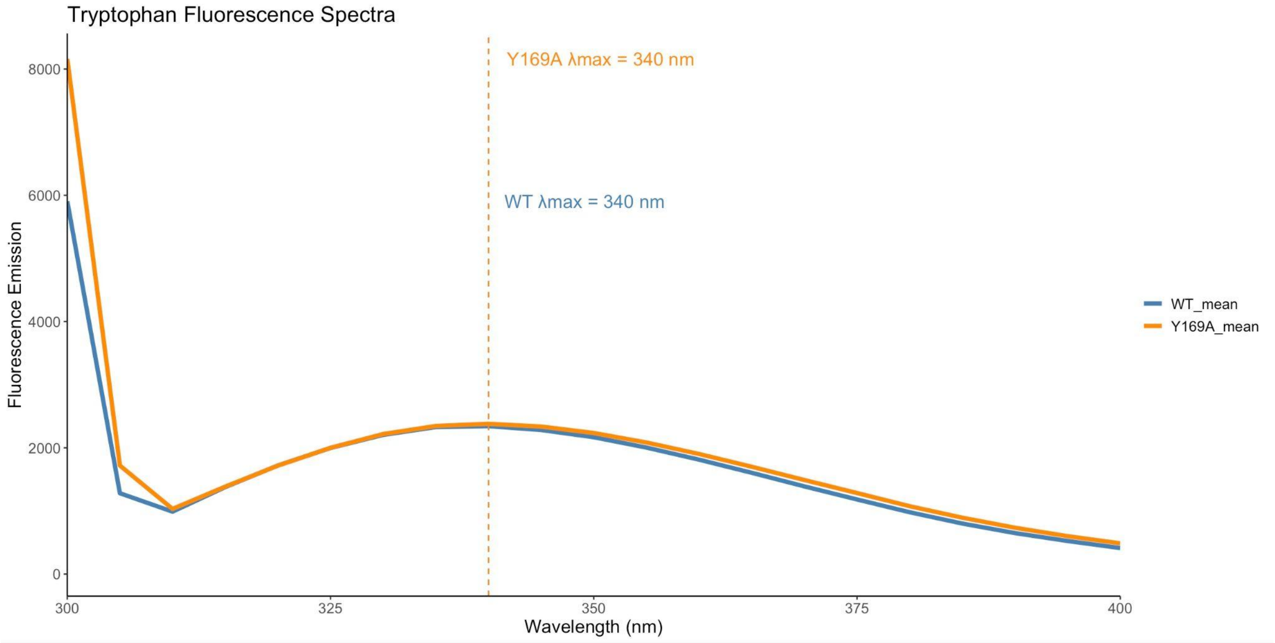


**Figure S9: Tryptophan emission spectra show conserved local environments in 5β-reductase.** The trace shows spectral data measured on a Spectra Max Pro with the same before-mentioned parameters. Data was also collected continuously at 25°C with 120 seconds of shaking prior to the first measurement. Each experimental condition was performed in biological triplicates alongside a triplicate buffer measurement (not pictured) (20mM Tris, 0.2M NaCl, pH: 8.5) used to correct for the background. *B. thetaiotaomicron* wild type 5β-reductase is shown as a mean of three replicates in blue, while Y169A mutant 5β-reductase is shown as a mean of three replicates in orange. Both emission spectra include a respective vertical, dotted line indicating the maximum peak of the curve.

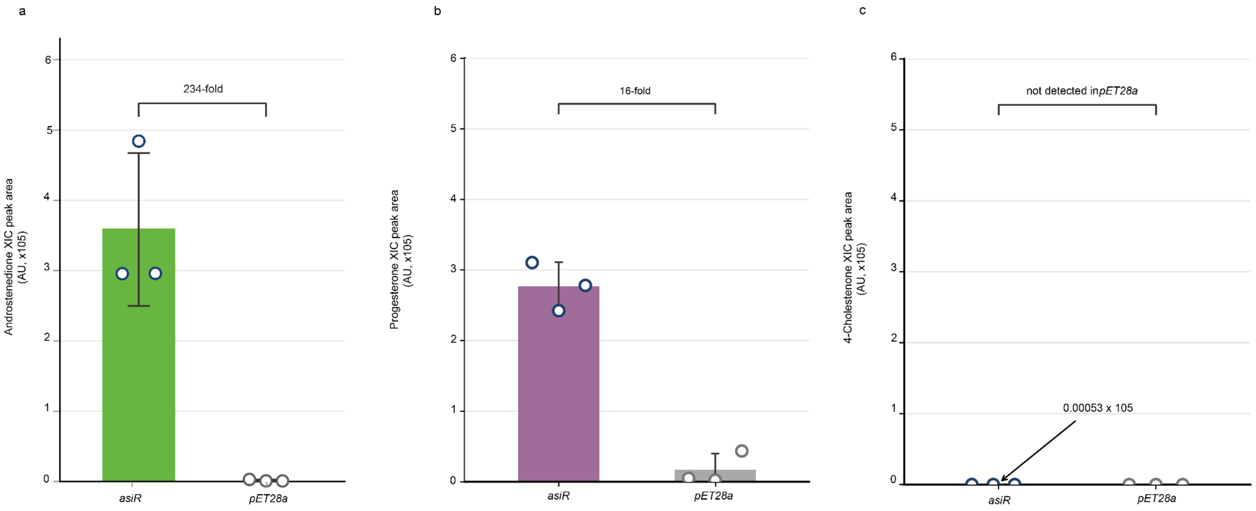

**Figure S10: Substrate preference of AsiR: Δ5-3β-hydroxysteroids but primarily DHEA.** Quantifying the area under the curve from LC-MS data of the 3-keto product formed from each substrate, comparing cells expressing *asiR* with the empty-vector control. All three panels share a common y-axis (XIC peak area, AU $\times 10^5$) to allow direct comparison between substrates. **(a)** Androstenedione ($[M+H]^+$ *m/z* 287.20, RT 7.35 min) from DHEA. **(b)** Progesterone ($[M+H]^+$ *m/z* 315.23, RT 8.22 min) from pregnenolone. **(c)** 4-Cholesten-3-one ($[M+H]^+$ *m/z* 385.35, RT 11.69 min) from cholesterol; the mean *asiR* signal is 0.00053 $\times 10^5$ AU, approximately [5,800]-fold below the androstenedione signal in **(a)**. Retention times for progesterone and cholestenone were assigned using authentic standards run under identical conditions and retention time for androstenedione was determined using LC-MS/MS. Bars show the mean of n = 3 biological replicates, with error bars indicating ± SD and open circles the individual replicates. Fold change is the ratio of group means; "not detected" indicates no peak above background at the expected retention time in any control replicate.

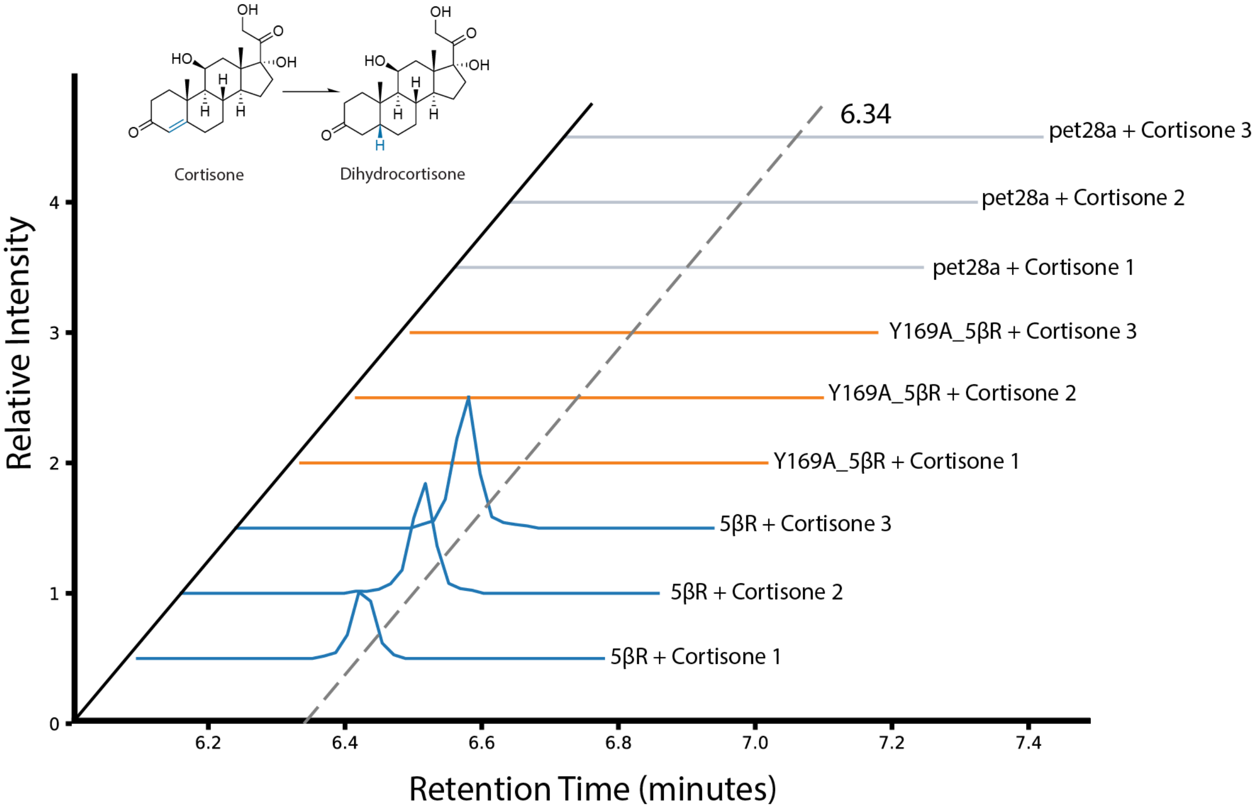


**Figure S11: Cortisone conversion by 5β-reductase.** LC-MS chromatogram demonstrates three biological replicates of 5βR (5β-reductase) incubated with cortisone (blue) compared to both the mutant Y169A 5βR with cortisone (orange) and the control vector backbone pet28a with cortisone (grey). The x-axis signals the retention time in minutes, while the y-axis shows the relative intensity of the metabolite. The retention time for dihydrocortisone (verified by standard) is shown using a dotted grey line. The reaction catalyzed by 5βR is illustrated in the upper left corner.

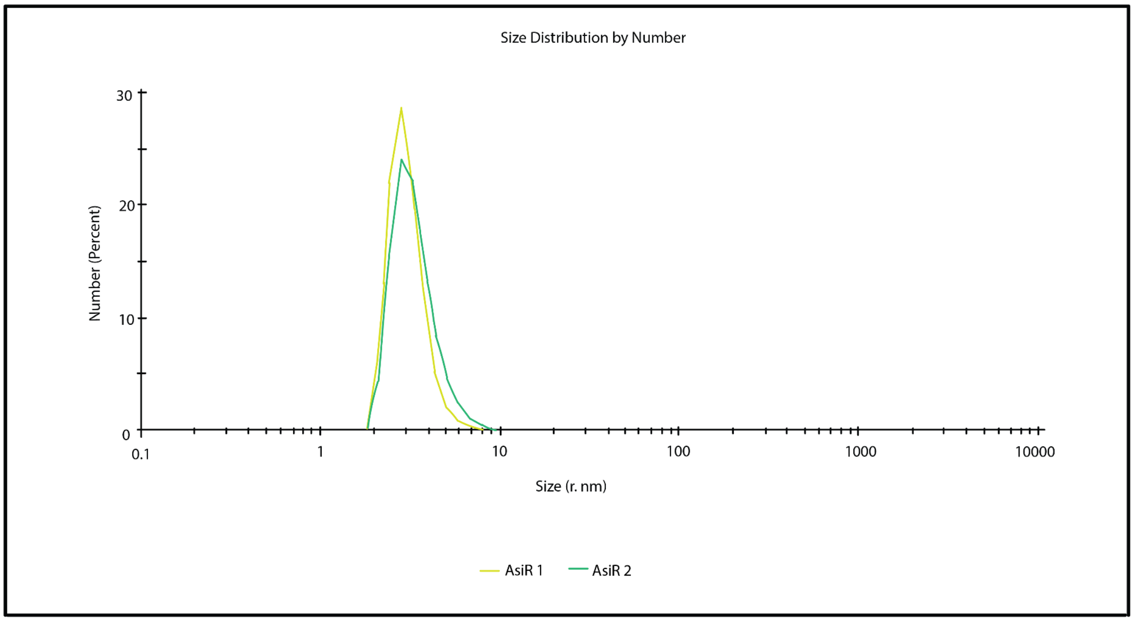


**Figure S12: Hydrodynamic radius of AsiR assessed by dynamic light scattering.** The hydrodynamic radius of the protein is displayed in nanometers on the x-axis and reports AsiR to be 2.8 nm monomer. The trace is captured by the Zetasizer. The size distribution of the sample reported by number to correct for the disproportionate representation of large aggregates in light scattering of distribution by intensity measurements. AsiR 1 represents the first technical measurement of the purified protein sample (light green) while AsiR 2 represents the second technical measurement (green). Each final measurement was the average of 15 measurements taken over the span of 120 seconds.

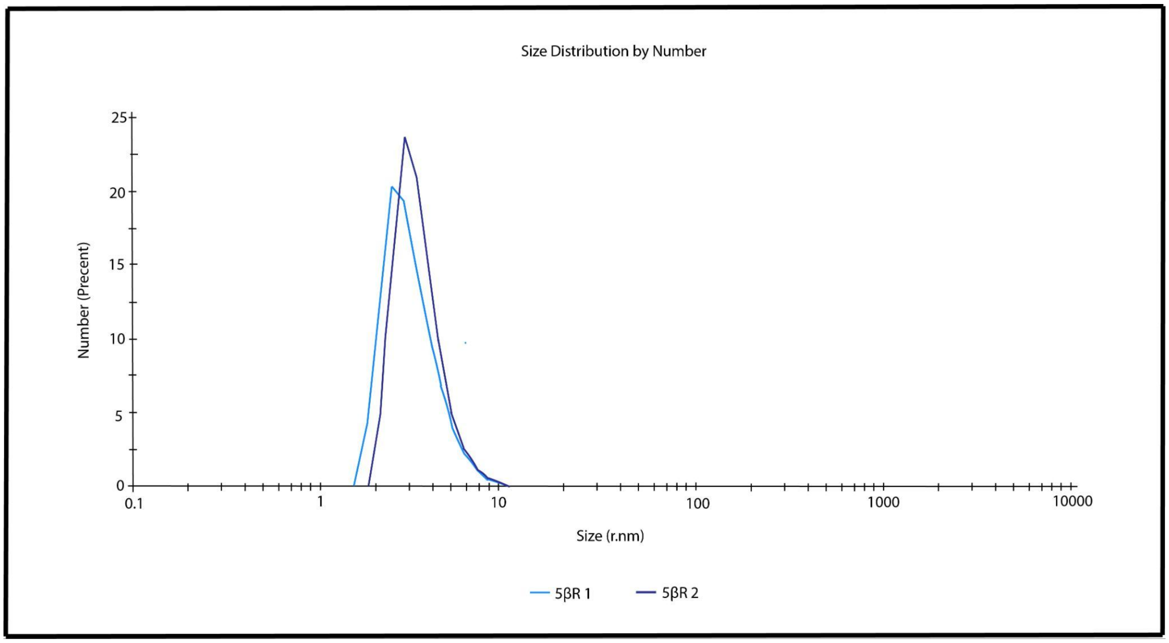

**Figure S13: Hydrodynamic radius of 5β-reductase assessed by dynamic light scattering.** The hydrodynamic radius of the protein is displayed in nanometers on the x-axis and reports 5β-reductase to be ~ 2.6 nm monomer. The size distribution of the sample reported by number to correct for the disproportionate representation of large aggregates in light scattering of distribution by intensity measurements. 5βR 1 represents the first technical measurement of the purified protein sample (light blue) while 5βR 2 represents the second technical measurement (dark blue). Each final measurement was the average of 15 measurements taken over the span of 120 seconds.

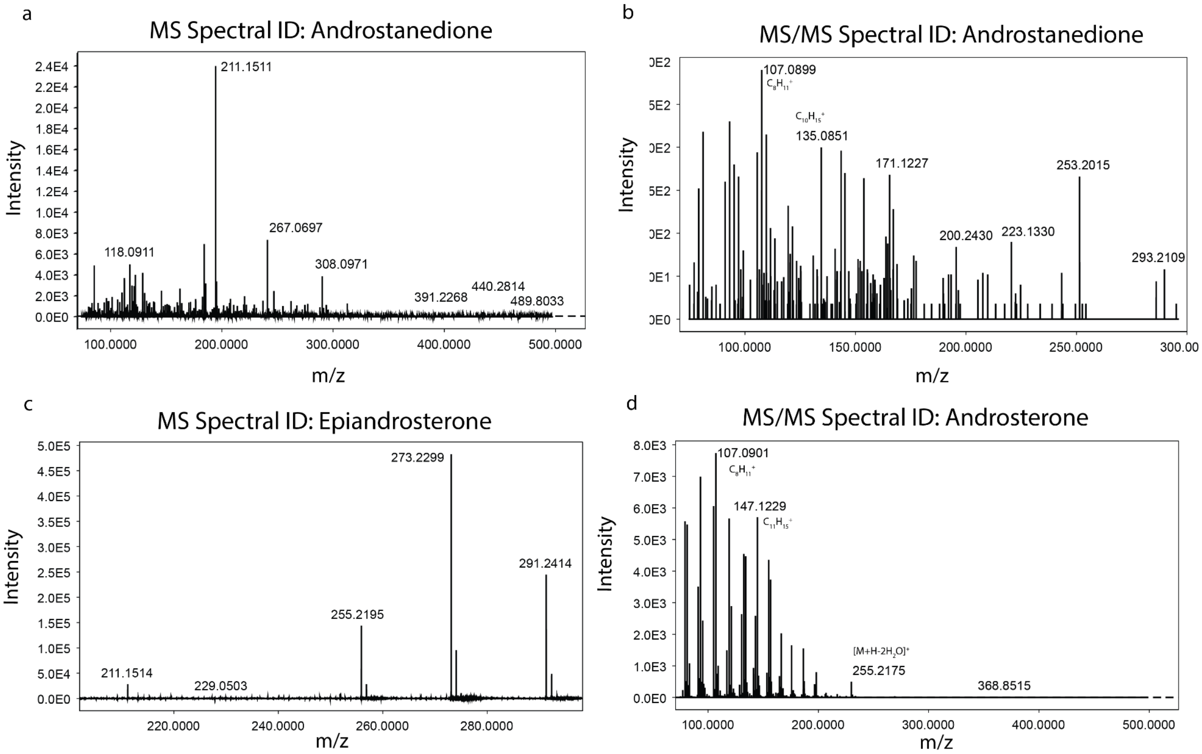


**Figure S14: MS and MS/MS spectral IDs support metabolite identification. (a)** LC-MS $MS_1$ spectrum shows peaks corresponding with precursor ions produced for protonated androstanedione at *m/z* 289.2. **(b)** LC-MS $MS_2$ spectrum shows peaks of fragment ions produced during collision energy of androstanedione. Known fragment chemical molecular formulas have been assigned to peaks. **(c)** LC-MS $MS_1$ spectrum of protonated epiandrosterone at *m/z* 291.2. **(d)** LC-MS $MS_2$ spectrum of epiandrosterone fragment ions produced during collision-induced dissociation. Known fragment chemical molecular formulas have been assigned to peaks. The observed precursor and fragment ions are consistent with standards.
